# Human genetic variation in MICA overcomes a conserved sarbecoviral immune evasion strategy

**DOI:** 10.64898/2026.12.13.773690

**Authors:** Yitong Chen, Jordan A. Hartmann, Mathias Viard, Madison R. Leone, Owen T. Glover, Chia-Ming Su, Uriel Bulow, Adam D. Nitido, Alejandro B. Balazs, Bruce Walcheck, Mohsan Saeed, Amy K. Barczak, Vivek Naranbhai, A. John Iafrate, Angelique Hoelzemer, Mary Carrington, Julie Boucau, Wilfredo F. Garcia-Beltran

## Abstract

Human genetic variation influences susceptibility to viral infection, yet underlying mechanisms remain poorly understood. SARS-CoV-2 ORF6, a sarbecovirus-defining accessory protein, downregulates cell-surface MICA stress ligands to evade NK-cell killing. We identify a common MICA polymorphism conferring resistance to this sarbecoviral immune evasion. Whereas most MICA variants were highly susceptible to ORF6-mediated downregulation, the common MICA*008 variant was near-completely resistant owing to its unique glycosylphosphatidylinositol anchor. ORF6 promoted shedding of susceptible MICA variants by triggering ADAM17 activity, to which MICA*008 was intrinsically resistant. ORF6 orthologs from diverse animal sarbecoviruses potently downregulated transmembrane-domain–containing MICA variants in humans cells, yet all failed to downregulate MICA*008. Across all tested ORF6 orthologs, MICA*008 drove substantially greater NK-cell killing than sheddable MICA*002. In a highly exposed pre-vaccine-era community cohort, *MICA*008* copy number associated with reduced susceptibility to SARS-CoV-2 infection. These findings establish human MICA polymorphism as a previously unrecognized determinant of NK-cell immunity against sarbecoviruses.

## Introduction

Sarbecoviruses are a subgenus of β-coronaviruses that continue to pose significant risk to human health, as evidenced by the SARS-CoV outbreak in 2002 and the COVID-19 pandemic. The diversity and evolution of sarbecoviruses among mammalian hosts allow them to subvert both innate and adaptive immunity to spillover and spread among humans, posing a challenge to global pandemic readiness. As such, there is a growing need to develop pan-sarbecoviral therapies, requiring a deeper understanding of immune evasion strategies shared among sarbecoviruses.

Evasion of cytotoxic cellular immunity is crucial for any virus to cross-over into and cause disease in humans. Natural killer (NK) cells are innate cytotoxic lymphocytes, serving as a front-line defense against viral infections, as demonstrated by the high susceptibility to viral infection in patients with NK cell deficiencies.^1–4^ NK-cell activity is governed by integrated signals from activating and inhibitory receptors that continuously engage healthy “self” ligands or detect “stress-induced self” or “non-self” ligands on the surface of surveilled cells. Among key activating receptors, NKG2D is expressed in virtually all NK cells (and CD8^+^ T cells) to sense stress ligands on target cells. While NKG2D itself is highly conserved across mammals, NKG2D ligands vary across species.^5^ In humans, major histocompatibility complex (MHC) class I chain-related protein A (MICA) is a polymorphic ligand of NKG2D that is upregulated in the setting of cellular stress, viral infection, DNA damage, or tumorigenesis.^6–8^ Immune evasion targeting this receptor-ligand axis has been documented in viruses and tumors, including transcriptional repression^9–12^, translational inhibition^13–16^, intracellular retention^17–19^, proteasomal and lysosomal degradation^20,21^, and enhanced metalloproteinase-mediated cleavage.^22,23^ This highlights the importance of the NKG2D–NKG2D ligand axis in host defense.^24–28^

We previously discovered that the sarbecovirus-defining accessory protein ORF6 downregulates MICA and other NKG2D ligands at the cell surface by inducing proteolytic cleavage, also known as ‘shedding’.^29^ However, several important questions stem from this work and remain unresolved. Firstly, it is unknown which proteases are responsible for ORF6-induced MICA shedding. Secondly, a prior study reported MICA polymorphisms that are associated with symptomatic COVID-19,^30^ but the mechanism has not yet been elucidated. Thirdly, ORF6 has acquired a D61L mutation in recent Omicron strains,^31^ which has been shown to reduce its binding to the host nuclear pore complex and impair its ability to evade cell-intrinsic immunity, but this mutation’s effect on MICA downregulation has not been assessed. Finally, while ORF6 is conserved across sarbecoviruses,^32,33^ it has yet to be determined if ORF6 orthologs from non-SARS-CoV-2 sarbecoviruses retain the ability to downregulate human MICA as a conserved sarbecoviral mechanism of escape from cytotoxic immunity, facilitating spillover events.

Here, we investigated the ability of sarbecoviral ORF6 to induce downregulation of human MICA in the setting of common human MICA polymorphisms across various SARS-CoV-2 strains and zoonotic sarbecoviruses. First, we found that ORF6 is both necessary and sufficient for MICA downregulation— with emerging SARS-CoV-2 variants showing a trend towards enhanced activity—and does so by increasing the enzymatic activity of the metalloproteinase ADAM17. Furthermore, we discovered that a common human MICA polymorphism that alters its transmembrane configuration abrogates its susceptibility to metalloproteinase-mediated cleavage induced by ORF6. Finally, we demonstrate that ORF6 orthologs derived from zoonotic sarbecoviruses also exhibit variant-dependent downregulation of MICA, which, in turn, significantly alters sensitivity to NK cell-mediated killing. Altogether, we revealed a previously unrecognized mechanism of innate immune evasion that is conserved among sarbecoviruses that may differentially affect human populations based on MICA polymorphism. This pivotal finding provides an important framework to further investigate the molecular mechanisms of sarbecovirus pathogenicity and identifies the ORF6–ADAM17–NKG2D ligand axis as a druggable target for the development of broad-spectrum antiviral therapies against the sarbecovirus family with significant pandemic potential.

## Results

### ORF6 is required for MICA surface downregulation

We previously identified ORF6 as a SARS-CoV-2 accessory protein that was sufficient to induce surface MICA downregulation via shedding.^29^ To determine whether ORF6 is required for MICA downregulation during live virus infection, we infected A549-ACE2 cells with wild type (WT) or ΔORF6 SARS-CoV-2 viruses and measured endogenous surface MICA by flow cytometry (**Figure 1A**). Of note, MICA expression on A549-ACE2 cells was measured using a cross-reactive MICA/MICB antibody (clone 6D4) given that surface expression of MICB is very low in this cell line.^29^ We observed that while WT virus-infected cells exhibited decreased surface MICA as expected,^29^ ΔORF6 SARS-CoV-2 failed to downregulate MICA in infected cells (**Figure 1B**). These data demonstrate that ORF6 is not only sufficient but also necessary for SARS-CoV-2-induced MICA downregulation.

**Figure 1:**
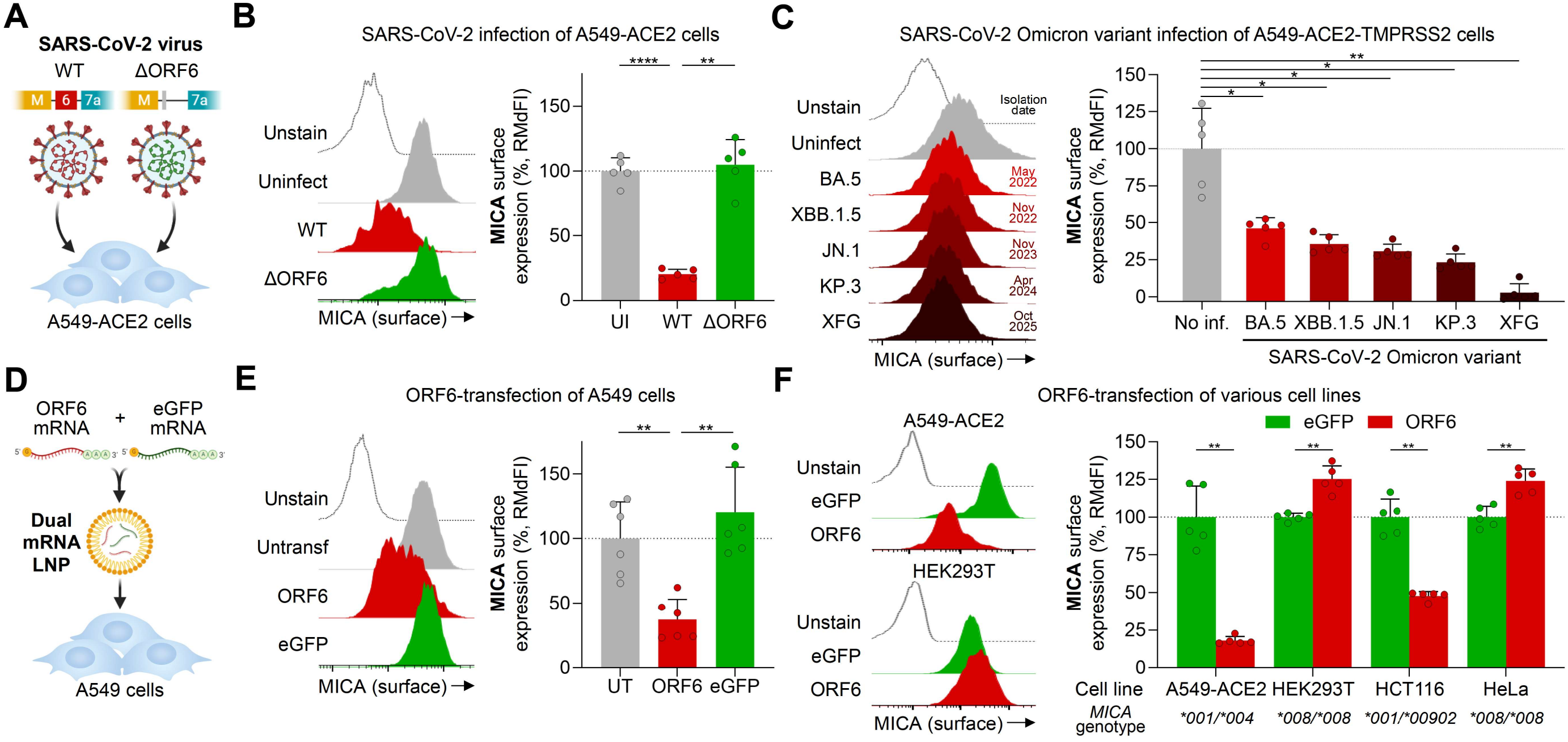
Sarbecoviral accessory protein ORF6 is necessary and sufficient for surface MICA downregulation in a *MICA* genotype-dependent manner. (A) Schematic of A549-ACE2 cells infected with wild-type (WT) SARS-CoV-2 virus or SARS-CoV-2 engineered with early stop codons in the ORF6 coding sequence (ΔORF6). Created with BioRender.com (B) Flow-cytometric analysis of endogenous surface MICA expression in nucleocapsid^+^ A549-ACE2 cells infected with WT or ΔORF6 SARS-CoV-2 at 48 h post-infection, compared with uninfected (Uninfect) and unstained (Unstain) controls. (C) Flow-cytometric analysis of endogenous surface MICA expression in nucleocapsid^+^ A549-ACE2-TMPRSS2 cells infected with the SARS-CoV-2 Omicron variants BA.5, XBB.1.5, JN.1, KP.3, or XFG at 48 h post-infection, compared with uninfected (Uninfect) and unstained (Unstain) controls. The time of isolation for each variant is shown. (D) Schematic of A549 cells transfected with mRNA-LNPs containing a 1:1 molar ratio of *in vitro*-transcribed ORF6 and eGFP mRNA. Created with BioRender.com (E) Flow-cytometric analysis of endogenous surface MICA expression in eGFP^+^ A549 cells transfected with mRNA-LNPs containing ORF6 + eGFP mRNA (ORF6) or eGFP mRNA alone (eGFP) at 36 h post-transfection, compared with untransfected (Untransf) and unstained (Unstain) controls. (F) Flow-cytometric analysis of endogenous surface MICA expression in eGFP^+^ A549-ACE2, HEK293T, HCT116, and HeLa cells transfected with mRNA-LNPs containing ORF6 + eGFP mRNA (ORF6) or eGFP mRNA alone (eGFP) at 36 h post-transfection, compared with unstained (Unstain) controls. *MICA* genotype of each cell line is shown. (**B**, **C**, **E, F**) Representative histograms and bar graphs of aggregate relative median fluorescence intensity (RMdFI), calculated as a percentage, are shown for *n* = 5 – 6 replicates. Bars and error bars indicate mean ± SD. One-way ANOVA was performed with correction for multiple comparisons. Statistical significance is denoted as follows: **** *p* < 0.0001, *** *p* < 0.001, ** *p* < 0.01, * *p* < 0.05.

### MICA downregulation by ORF6 is conserved among emerging SARS-CoV-2 variants

Next, to determine whether the observed effect of SARS-CoV-2 ORF6 is strain-specific, we infected cells with recently emerged Omicron subvariants—BA.5, XBB.1.5, JN.1, KP.3, and XFG—isolated near their respective pandemic wave peaks. A549 cells expressing both ACE2 and TMPRSS2 receptors were used given their enhanced infection rate with Omicron variants.^34^ Consistent with our results from the original WT SARS-CoV-2 virus, cells infected by all strains significantly reduced surface MICA expression, with a trend towards enhanced downregulation with more recent strains (**Figure 1C**). Of note, all strains contained near identical ORF6 protein sequences except for a C-terminal D61L mutation in the four most recent strains—XBB.1.5, JN.1, KP.3, and XFG. D61L has been shown to reduce ORF6 binding to the Nup98-Rae1 nuclear pore complex,^35–39^ but we found that it does not impact ORF6 downregulation of MICA. This high ORF6 sequence conservation and preserved MICA downregulation with emerging variants suggests that ORF6-mediated disruption of NKG2D ligand expression is crucial for SARS-CoV-2 to persist among humans.

### ORF6-mediated downregulation of MICA depends on variant-specific transmembrane configuration

Having observed endogenous MICA downregulation in A549 cells, we examined whether this effect occurs across different cell lines. We generated immunosilent modified mRNA encoding ORF6 and eGFP (to detect transfected cells) by *in vitro* transcription. Wild type A549 cells were transfected with lipid nanoparticles containing a 1:1 mixture of eGFP and ORF6 mRNA or eGFP mRNA alone (eGFP) (**Figure 1D**). As previously observed,^29^ measurement of surface MICA expression post-transfection demonstrated that ORF6 alone, in the absence of other SARS-CoV-2 proteins, was sufficient to cause substantial MICA downregulation as comparable to that observed during live virus infection in A549 and A549-ACE2 cells (**Figure 1E-F**). Surprisingly, however, ORF6 mRNA transfection failed to downregulate MICA in HEK293T and HeLa cells (**Figure 1F**). In contrast, ORF6 mRNA transfection of HCT116 cells recapitulated the MICA downregulation observed in A549 cells (**Figure 1F**). Given the extensive polymorphism of MICA among humans, we ascertained the MICA genotypes of these cell lines and found that A549 cells are *MICA*001/*004*, HCT116 cells are *MICA*001/*00902*, and both HEK293T and HeLa cells are *MICA*008* homozygous.^40,41,42^ We therefore hypothesized that MICA variants exhibited differential susceptibility to ORF6-induced shedding and examined four common MICA variants: MICA*001, MICA*002, MICA*004, and MICA*008, all of which differ in their ectodomain sequence and transmembrane configuration (**Figure 2A**).^30,43^ We designed N-terminally FLAG-tagged versions of each variant to enable sensitive and comparable surface detection without interference of endogenously expressed MICA and MICB variants. These FLAG-tagged MICA (^FLAG^MICA) variants were transduced into A549-ACE2 cells and confirmed to be stably expressed at comparable levels by FLAG staining (**Figure S1A**). Notably, each variant was found to exhibit differential binding to anti-MICA and anti-MICA/MICB antibodies, highlighting the importance of a FLAG tag in our design (**Figure S1A**). Furthermore, we also confirmed binding to NKG2D by NKG2D-Fc fusion protein staining, with MICA*002 and MICA*008 exhibiting higher binding to NKG2D than MICA*001 and MICA*004 (**Figure S1A**). Expression of other ligands on each cell line (e.g., tetherin, HLA class I) remained equivalent (**Figure S1B**).

**Figure 2:**
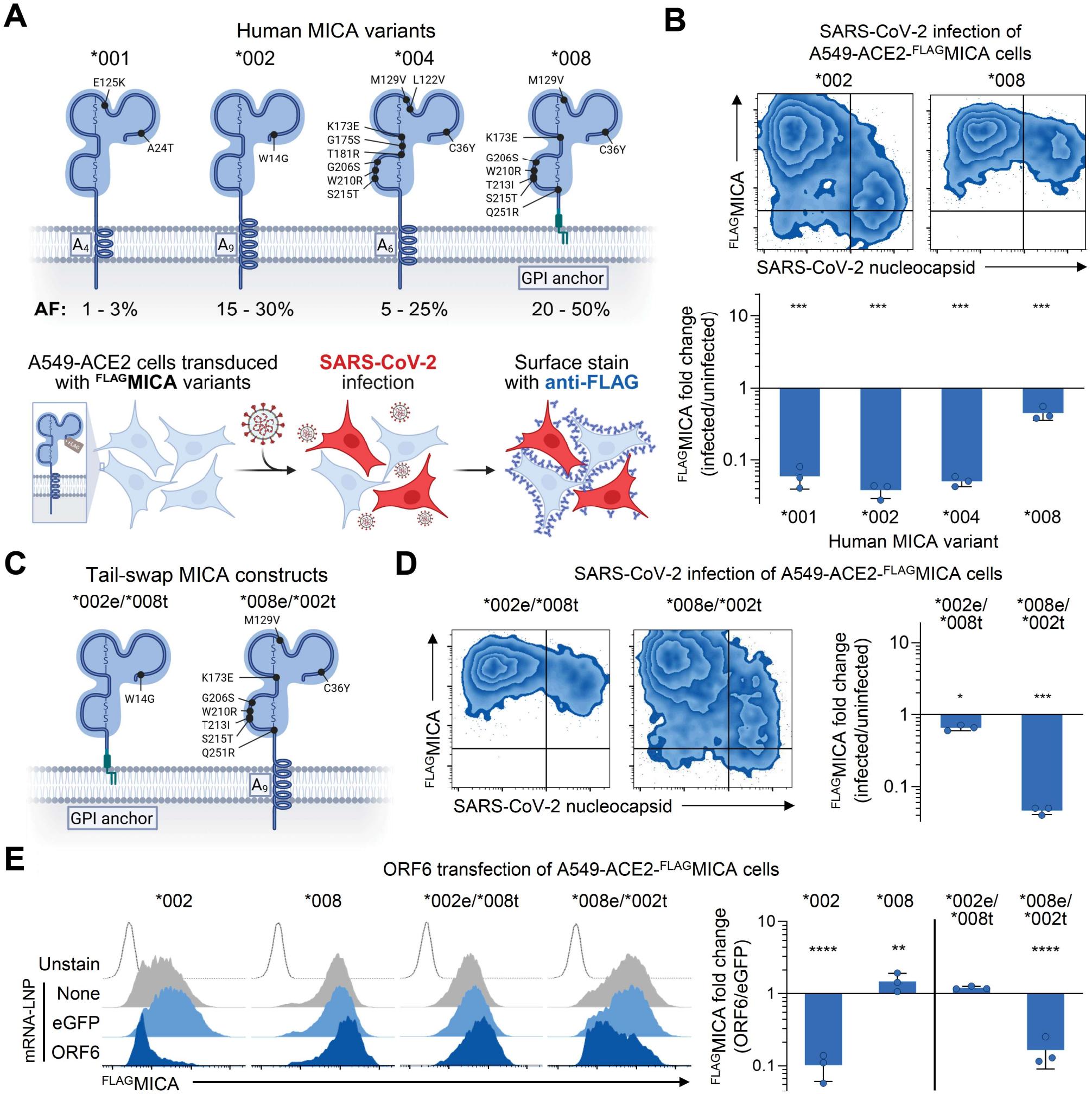
SARS-CoV-2 virus–induced and ORF6-mediated downregulation of MICA variants is dependent on their transmembrane configuration, with MICA*008 showing near-complete resistance. (A) Schematic of proteins encoded by human MICA variants (*001, *002, *004, and *008), highlighting ectodomain polymorphisms relative to consensus, membrane-anchoring configurations, and population allele frequencies (AF), together with the experimental strategy for infecting FLAG-tagged MICA-expressing A549-ACE2 (A549-ACE2-^FLAG^MICA) cells with SARS-CoV-2 and assessing ^FLAG^MICA surface modulation by FLAG staining. Created with BioRender.com (B) Flow-cytometric analysis of fold change in ^FLAG^MICA surface expression in nucleocapsid^+^ versus nucleocapsid^−^ A549-ACE2-^FLAG^MICA cell lines at 48 h post-infection with SARS-CoV-2. (C) Schematic of MICA tail-swap constructs (*002e/*008t and *008e/*002t) generated by interchanging the transmembrane domain-containing C terminus of MICA*002 with the GPI-anchor sequence-containing C terminus of MICA*008. Created with BioRender.com (D) Flow-cytometric analysis of fold change in ^FLAG^MICA surface expression in nucleocapsid^+^ versus nucleocapsid^−^ A549-ACE2 cells expressing tail-swap ^FLAG^MICA constructs at 48 h post-infection with SARS-CoV-2. (E) Flow-cytometric analysis of fold change in ^FLAG^MICA surface expression in eGFP^+^ A549-ACE2-^FLAG^MICA cells (*002, *008, *002e/008t, and *008e/*002t) after transfection with mRNA-LNPs containing ORF6 + eGFP mRNA (ORF6) or eGFP mRNA alone (eGFP) at 36 h post-transfection, compared with untransfected (None) and unstained (Unstain) controls. (**B, D, E**) Representative flow cytometry plots and histograms show surface FLAG staining of A549-ACE2 cells expressing indicated ^FLAG^MICA constructs. Bar graphs show fold change of surface FLAG median fluorescence intensity (MdFI) of infected cells relative to uninfected cells (**B** and **D**) or ORF6 transfected cells relative to the eGFP only transfected cells (**E**) for *n* = 3 replicates. Bars and error bars indicate mean ± SD. One-way ANOVA was performed with correction for multiple comparisons. Statistical significance is denoted as follows: **** *p* < 0.0001, *** *p* < 0.001, ** *p* < 0.01, * *p* < 0.05.

To determine whether MICA polymorphism influences susceptibility to SARS-CoV-2–mediated downregulation, FLAG-tagged MICA–expressing cell lines were infected with WT SARS-CoV-2, and surface MICA expression was quantified. Downregulation was strongly variant dependent: MICA*002, MICA*004, and MICA*001 showed marked reductions in surface expression (27-fold, 20-fold, and 18-fold, respectively), whereas MICA*008 showed only a modest decrease (2.3-fold) (**Figure 2B**). Notably, these variants differ substantially in their transmembrane domain (TMD) architecture. MICA*001 contains a tetra-alanine (A_4_) repeat, MICA*002 a nona-alanine (A_9_) repeat, MICA*004 a hexa-alanine (A_6_) repeat, and MICA*008 lacks a conventional TMD and instead contains a glycosylphosphatidylinositol (GPI) anchor (**Figure 2A**). Given these structural differences, we hypothesized that the observed gradient of downregulation was determined by the membrane-anchoring region. To test this, tail-swap chimeras were generated: MICA*002e/*008t, consisting of the MICA*002 ectodomain fused to the GPI-anchored tail of MICA*008, and MICA*008e/*002t, consisting of the MICA*008 ectodomain fused to the A_9_ TMD of MICA*002 (**Figure 2C**). MICA*008e/*002t, which contains the MICA*002 TMD, underwent robust downregulation (22-fold), comparable to that observed for MICA*002. In contrast, MICA*002e/*008t showed minimal downregulation (1.5-fold), similar to MICA*008 (**Figure 2D**). Together, these findings demonstrate that TMD structure is the primary determinant of MICA variant-specific susceptibility to SARS-CoV-2–induced MICA downregulation.

To determine whether ORF6 alone is sufficient to reproduce the variant-specific downregulation pattern observed during live SARS-CoV-2 infection, ORF6 mRNA was transfected into A549-ACE2 cells expressing FLAG-tagged MICA variants, and surface ^FLAG^MICA expression was measured. Consistent with the results of live virus infection, MICA*008 and the MICA*002e/*008t chimera were resistant to ORF6-mediated surface downregulation, whereas MICA*002 and the MICA*008e/*002t chimera were significantly downregulated following ORF6 expression (**Figure 2E**). Together, these findings show that the transmembrane domain structure of MICA is the key determinant of susceptibility to ORF6-mediated surface downregulation, and that GPI-anchored MICA*008 escapes this viral immune evasion mechanism.

### ADAM17 mediates ORF6-induced MICA downregulation

To elucidate the mechanism of ORF6-mediated downregulation of susceptible MICA variants, we infected A549-ACE2-^FLAG^MICA cell lines with SARS-CoV-2 and treated with inhibitors targeting distinct degradation pathways: (*i*) MG-132, a proteasome inhibitor, (*ii*) concanamycin A, a lysosomal acidification inhibitor, and (*iii*) 7C6, an anti-MICA/MICB α3 domain antibody that blocks proteolytic shedding of MICA/MICB.^44^ While proteasome and lysosomal inhibitors had no effect on SARS-CoV-2-mediated downregulation of MICA*002 or the MICA*008e/*002t chimera, 7C6 treatment rescued surface expression of these shedding-susceptible constructs (**Figure S2A**). Conversely, surface expression of shedding-resistant MICA*008 and MICA*002e/*008t chimera was largely unaffected by either infection or inhibitor treatment. In concordance with previous findings,^29^ these results indicate that SARS-CoV-2-induced MICA downregulation occurs through protease-mediated shedding rather than proteasomal or lysosomal degradation.

We next quantified the extent of 7C6-mediated rescue across MICA variants following SARS-CoV-2 infection. 7C6 treatment restored surface expression of MICA*002 and MICA*004, indicating that TMD isoforms dictate susceptibility to metalloproteinase-mediated shedding (**Figure 3A**). Notably, 7C6 did not completely restore expression of MICA*001, which has the shortest TMD (A_4_ versus A_6_ and A_9_ in MICA*004 and *002, respectively), and had minimal effect on MICA*008. In concordance with this, the GPI-anchored MICA*002e/*008t chimera was also minimally affected by 7C6, while expression of TMD (A_9_)-containing MICA*008e/*002t chimera was significantly rescued by 7C6. We therefore focused subsequent mechanistic studies on MICA*002-expressing cells, as this variant exhibits maximal susceptibility to shedding and is common in the human population.^45^

**Figure 3:**
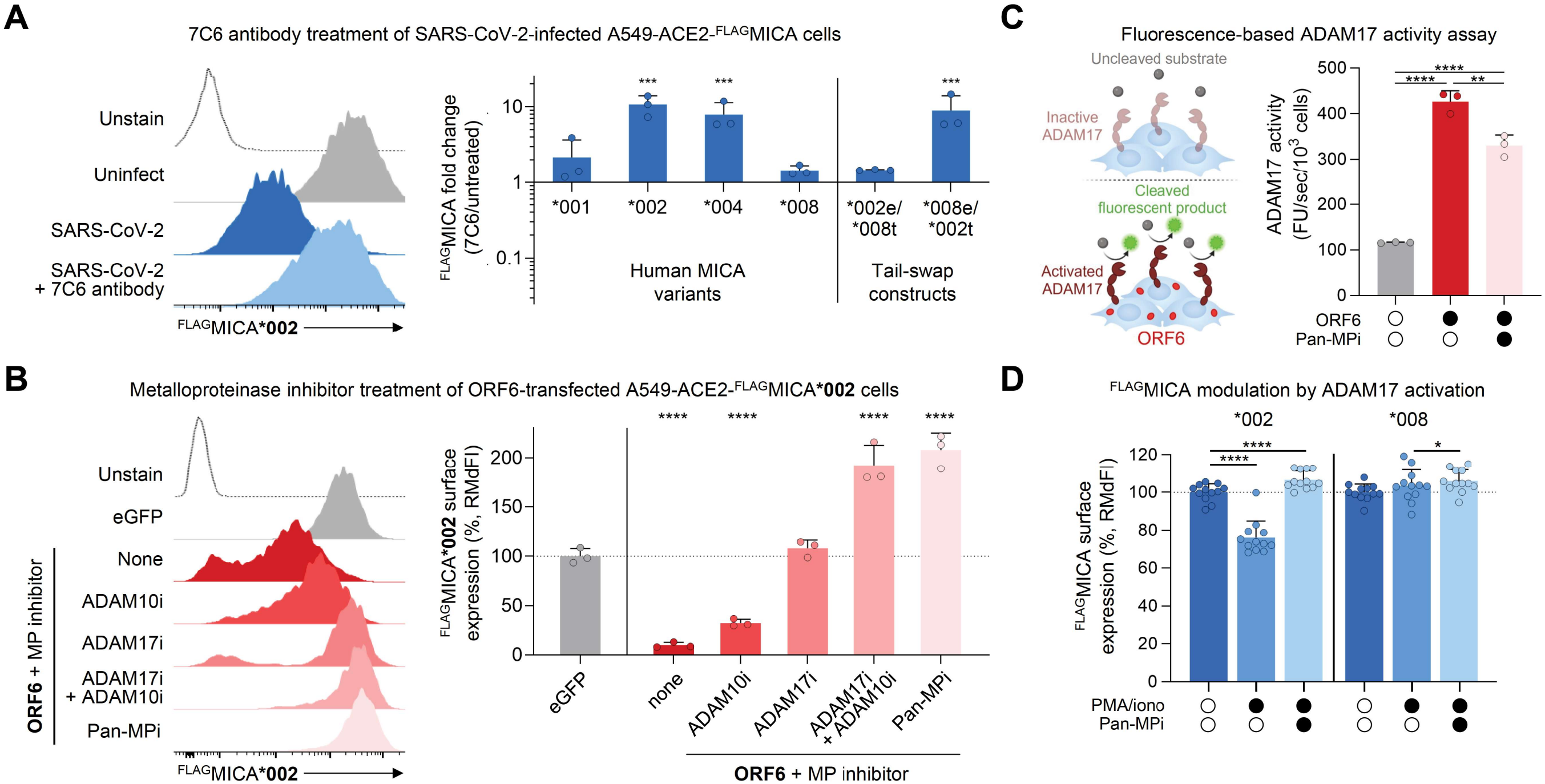
ORF6-induced shedding of susceptible MICA variants is mediated by ADAM17 activation, whereas MICA*008 shows resistance to ADAM17 cleavage. (A) Flow-cytometric analysis of fold change in ^FLAG^MICA surface expression in nucleocapsid^+^ A549-ACE2-^FLAG^MICA cells (*001, *002, *004, *008, *002e/*008t, and *008e/*002t) after infection with SARS-CoV-2 and treatment with the MICA shedding-inhibiting monoclonal antibody 7C6 (25 µg/mL, added at 24 h post-infection) or no treatment at 48 h post-infection. Representative histograms show ^FLAG^MICA*002 expression in cells that were infected and treated (SARS-CoV-2 + 7C6 antibody), infected only (SARS-CoV-2), uninfected (Uninfect), and unstained (Unstain). Bar graph shows fold change in FLAG MdFI in 7C6-treated relative to untreated SARS-CoV-2-infected (nucleocapsid^+^) cells for *n* = 3 replicates. (B) Flow-cytometric analysis of ^FLAG^MICA*002 surface expression in eGFP^+^ A549-ACE2-^FLAG^MICA*002 cells transfected with eGFP only mRNA-LNPs or transfected with ORF6 + eGFP mRNA-LNPs and treated with (1) nothing (None), (2) GI254023X (10 μM), an ADAM10 inhibitor (ADAM10i); (3) an anti-ADAM17 antibody (clone D1(A12), 10 µg/mL) that inhibits its catalytic activity (ADAM17i); (4) a combination of GI254023X and anti-ADAM17 antibody (ADAM17i + ADAM10i); and (5) batimastat (10 μM), a pan-metalloproteinase (pan-MP) inhibitor (Pan-MPi) at 36 h post-transfection. Representative histograms show ^FLAG^MICA*002 expression in transfected cells relative to unstained (Unstain) and bar graph shows aggregate RMdFI, calculated as a percentage, for *n* = 3 replicates. (C) ADAM17 enzymatic activity in eGFP^+^ A549-ACE2 cells transfected with eGFP mRNA-LNPs (no ORF6) or ORF6 + eGFP mRNA-LNPs (ORF6) with and without batimastat (10 μM; Pan-MPi) at 36-h post-transfection. A schematic of fluorescence-based ADAM17 activity (left, created with BioRender.com) and bar graphs (right) with aggregate data of ADAM17 enzymatic activity, calculated as fluorescence increase over time per 10^3^ cells, after addition of 100 μM ADAM17 fluorogenic substrate is shown. (D) Flow-cytometric analysis of ^FLAG^MICA surface expression in HEK293T-^FLAG^MICA cells (*002 and *008) pre-treated with brefeldin A (5 µg/mL) for 2 h followed by treatment with (1) nothing, (2) PMA (50 ng/mL) and ionomycin (1 µg/mL) (PMA/iono), or (3) PMA, ionomycin, and batimastat (10 µM; Pan-MPi) for 1 h with continued presence of brefeldin A. Bar graph shows aggregate ^FLAG^MICA*002 (left) and ^FLAG^MICA*008 (right) RMdFI calculated as a percentage for *n* = 12 replicates. (**A**-**D**) One-way ANOVA (**A**-**C**) or two-way ANOVA (**D**) was performed with correction for multiple comparisons. Bars and error bars indicate mean ± SD. Statistical significance is denoted as follows: *** *p* < 0.001, ** *p* < 0.01.

To identify the metalloproteinase(s) mediating ORF6-induced MICA cleavage, we employed selective inhibitors: (*i*) batimastat, a potent pan-metalloproteinase inhibitor that targets ADAM17, ADAM10, and all matrix metalloproteinases (MMPs), (*ii*) GI254023X, an inhibitor selective for ADAM10 (with weak ADAM17 inhibition activity), and (*iii*) an anti-ADAM17 antibody (clone D1(A12)) that specifically inhibits ADAM17 catalytic activity.^46^ These targets were selected based on prior studies demonstrating the involvement of ADAM10, ADAM17, and a subset of MMPs in MICA/MICB shedding from tumor cells.^27,28,47–49^ Of note, ADAM10 has been shown to be constitutively expressed with baseline activity in cell lines while ADAM17 is canonically induced by cellular activation.^28,46,50,51^ MMPs have both constitutive and induced activity either in membrane-bound or secreted forms.^52–54^

Following transfection of A549-ACE2-^FLAG^MICA*002 cells with ORF6 mRNA and treatment with the indicated metalloproteinase inhibitors (**Figure 3B**), we assessed modulation of surface MICA*002 expression. We found that the pan-metalloproteinase inhibitor batimastat rescued surface MICA*002 expression beyond baseline levels, likely due to inhibition of baseline metalloproteinase activity. Selective ADAM10 inhibition with GI254023X (which also has partial ADAM17 inhibition activity) showed weak partial rescue of MICA*002 expression, while specific inhibition of ADAM17 with the anti-ADAM17 antibody completely restored surface MICA*002 expression to baseline levels (**Figure 3B**). Dual inhibition with GI254023X and anti-ADAM17 antibody demonstrated increased MICA*002 expression beyond baseline levels similar to batimastat, suggesting that ADAM10 may have a cooperative role in ORF6-mediated cleavage of MICA (**Figure 3B**). Altogether, these data demonstrate that ADAM17 is the primary metalloproteinase mediating ORF6-induced MICA cleavage, with ADAM10 potentially playing a secondary role.

### ORF6 upregulates ADAM17 activity to enhance MICA shedding

Having identified ADAM17 as the most relevant metalloproteinase for ORF6-induced MICA shedding, we next investigated how ORF6 enhances its activity. We hypothesized that ORF6 enhances MICA shedding either by increasing metalloproteinase surface expression or by directly augmenting enzymatic activity. We first examined the surface expression of ADAM17 and ADAM10 and found that both ADAM17 and ADAM10 were expressed at baseline in A549-ACE2 cells (**Figure S2B**). However, after ORF6 mRNA transfection, ADAM17 and ADAM10 expression slightly decreased rather than increased at the cell surface (**Figure S2B**). Interestingly, several studies have reported that ADAM17 activation results in surface downregulation due to internalization within 30-90 min,^55,56^ and that endocytosis also contributes to surface expression modulation of ADAM10.^57,58^ These findings indicate that surface expression of metalloproteinases does not accurately predict their activity.

To directly assess whether ORF6 enhances metalloproteinase enzymatic activity, we employed a fluorogenic ADAM17 substrate assay. We found that ORF6 expression in A549-ACE2 cells significantly increased extracellular fluorescence substrate cleavage, indicating heightened ADAM17 enzymatic activity in ORF6-expressing cells, which could be partially inhibited by batimastat (**Figure 3C**). These data demonstrate that ORF6 enhances MICA downregulation by directly augmenting ADAM17 enzymatic activity.

### Reduced susceptibility of MICA*008 to ORF6-induced downregulation is due to intrinsic resistance to ADAM17 cleavage

Having demonstrated that ORF6 induces downregulation of MICA*002 via ADAM17-mediated cleavage, we sought to understand why MICA*008 was insusceptible to ORF6-mediated downregulation despite bearing the same proteolytic cleavage site for ADAM17 as other MICA variants (**Figure S2C**). To first examine ADAM17 cleavage susceptibility, we directly stimulated ADAM17 activity in cell lines expressing ^FLAG^MICA*002 or ^FLAG^MICA*008 via treatment with phorbol 12-myristate 13-acetate (PMA; a protein kinase C [PKC] activator) and ionomycin (a calcium ionophore).^59–61^ We pretreated the cells with brefeldin A to block MICA replenishment at the cell surface and ensure that changes in surface MICA reflect shedding alone, without confounding from *de novo* protein synthesis or intracellular trafficking. After 1 hour of PMA/ionomycin treatment, we observed significant downregulation of surface ^FLAG^MICA*002 expression that could be rescued with the pan-metalloproteinase inhibitor batimastat, consistent with ADAM17 activation and shedding (**Figure 3D**). In contrast, surface ^FLAG^MICA*008 expression remained unchanged regardless of PMA/ionomycin treatment or pan-metalloproteinase inhibition (**Figure 3D**), demonstrating that MICA*008 has intrinsic resistance to ADAM17-mediated shedding. These findings show that GPI-anchored MICA*008 is refractory to ADAM17 cleavage and provide a molecular basis for the variant-specific susceptibility of MICA to ORF6-induced shedding.

### ORF6 orthologs from zoonotic sarbecoviruses potently downregulate susceptible human MICA variants

Next, we examined whether this immune evasion mechanism via MICA downregulation is conserved across sarbecoviruses, given that ORF6 is a sarbecovirus-defining accessory protein uniquely conserved among SARS-CoV-2, SARS-CoV, and related zoonotic viruses.^32,62^ To test whether ORF6 sequences from these sarbecoviruses were also able to engage in immune evasion in human cells, we transfected A549 cells with *in vitro* transcribed mRNA encoding ORF6 orthologs derived from the following sarbecoviruses (with percent sequence similarity to wild-type SARS-CoV-2 ORF6 and organism of isolation indicated): SARS-CoV SZ3 (85.2%, civet), GX-P5L (98.4%, pangolin), ZXC21 (93.4%, bat), and WIV-1 (88.5%, bat).^29,63^ Of note, RaTG13 derived from bats has an identical ORF6 sequence to wild-type SARS-CoV-2,^29,64^ and the human derived SARS-CoV Tor2 strain has an identical ORF6 sequence to the civet-derived SARS-CoV SZ3 strain.^63^ Flow cytometric analysis revealed that all sarbecoviral ORF6 orthologs tested downregulated endogenous human MICA similar to SARS-CoV-2 ORF6, showing functional conservation despite partial sequence divergence (**Figure S3A**). Several of these viruses have either caused outbreaks or have demonstrated the ability to infect human cells.^65^ Our findings demonstrate that these viruses also possess ORF6-mediated MICA downregulation as a shared immune evasion strategy, heightening their potential as pandemic threats.

### MICA*008 resists sarbecoviral ORF6–mediated downregulation and rescues NK-cell killing

To determine the extent to which sarbecoviral ORF6-mediated immune evasion is influenced by MICA polymorphism, surface downregulation of MICA*002 and MICA*008 was assessed after expression of zoonotic sarbecoviral ORF6 orthologs. Whereas MICA*002 was potently downregulated, MICA*008 resisted downregulation by all tested orthologs (**Figure 4A**). To test the functional consequence of this variant-specific effect, we measured NK-cell killing of A549-ACE2 cells expressing either MICA*002 or MICA*008 that were transfected with individual sarbecoviral ORF6 orthologs or eGFP control and co-cultured with primary human NK cells (**Figure 4B, C**). Target cells transfected with eGFP showed similarly low levels of NK-cell killing regardless of the MICA variant expressed (26% for MICA*002 versus 28% for MICA*008; *p* = 0.93) (**Figure 4D**), consistent with the comparable NKG2D binding observed for these variants (**Figure S1A**). In contrast, expression of SARS-CoV-2 ORF6 resulted in substantially greater NK-cell killing of MICA*008-expressing cells than MICA*002-expressing cells (65% for MICA*002 versus 93% for MICA*008; *p* = 0.002), indicating that ORF6-mediated escape of NK-cell killing that occurs when MICA*002 is present can be rescued with MICA*008 (**Figure 4D**). A similar pattern was observed across all sarbecoviral ORF6 orthologs tested (**Figure 4D**), supporting a conserved mechanism of sarbecoviral escape from NKG2D-dependent NK-cell immunity with shedding-susceptible MICA variants that is lost when MICA*008 is present.

**Figure 4:**
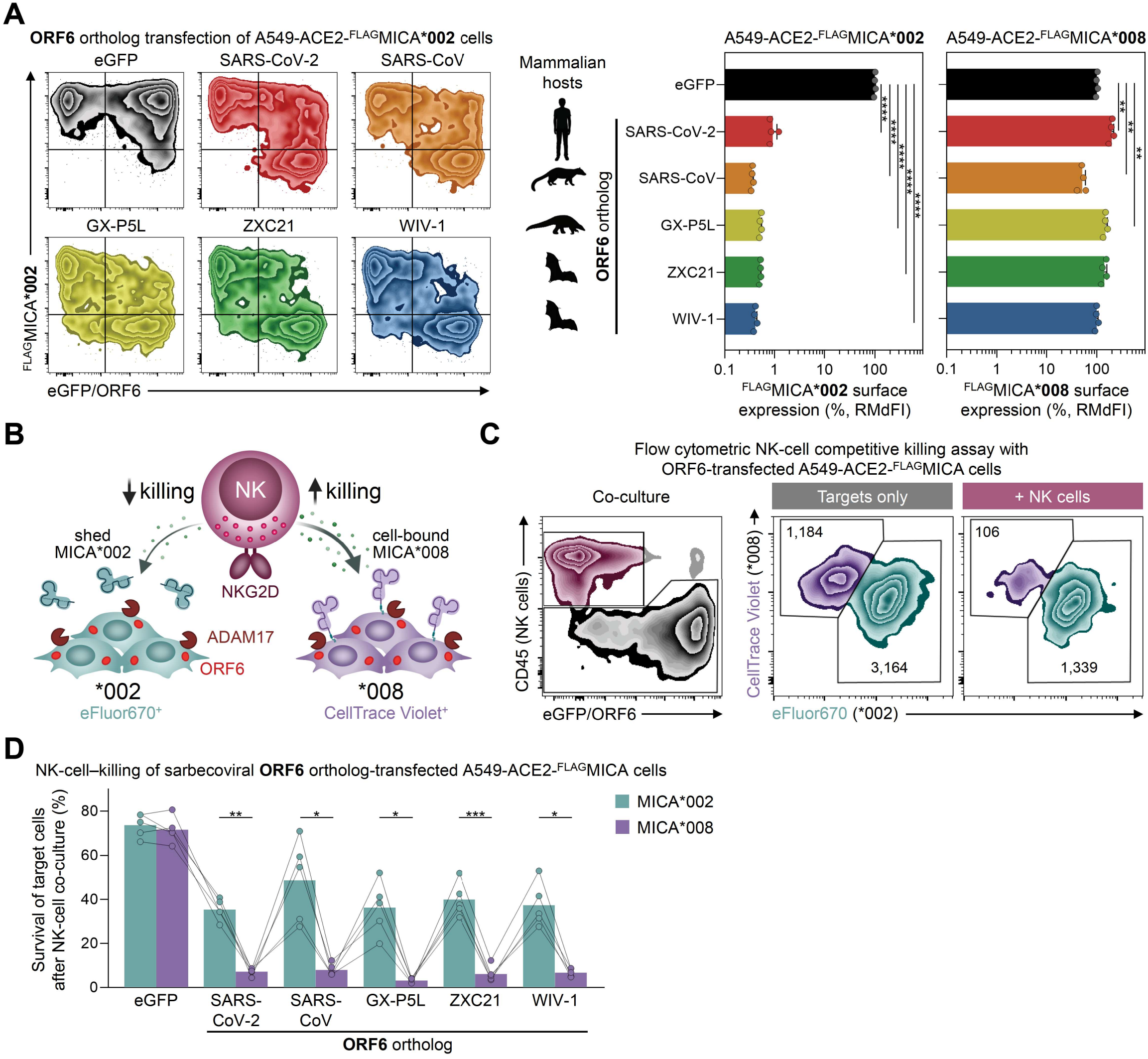
Human and zoonotic sarbecoviral ORF6 orthologs downregulate susceptible MICA variants, whereas MICA*008 resists downregulation and rescues NK-cell killing. (A) Flow-cytometric analysis of ^FLAG^MICA surface expression in A549-ACE2-^FLAG^MICA cells (*002 and *008) transfected with eGFP-only mRNA-LNPs (eGFP) or mRNA-LNPs containing a 1:1 molar ratio mixture of eGFP mRNA + ORF6 ortholog mRNA at 36 h post-transfection. The following sarbecoviral ORF6 orthologs were tested (with percent sequence similarity to wild-type SARS-CoV-2 ORF6 and organism of isolation indicated): SARS-CoV SZ3 (85.2%, civet), GX-P5L (98.4%, pangolin), ZXC21 (93.4%, bat), and WIV-1 (88.5%, bat). Representative flow cytometry plots show ^FLAG^MICA*002 expression in transfected cells. Bar graph shows aggregate RMdFI, calculated as a percentage, of ^FLAG^MICA*002 (left) and ^FLAG^MICA*008 (right) in eGFP^+^ A549-ACE2-^FLAG^MICA cells (*002 and *008) cells for *n* = 4 replicates. (B) Schematic of NK-cell competitive killing assay with primary human NK cells co-cultured with ORF6-transfected A549-ACE2-^FLAG^MICA*002 cells (*002) labeled with Cell Proliferation Dye eFluor670 and A549-ACE2-^FLAG^MICA*008 cells (*008) labeled with CellTrace Violet. Created with BioRender.com. (C) Representative flow cytometry gating scheme for assessing survival of target cells after NK-cell co-culture. (D) Survival of A549-ACE2 cells expressing ^FLAG^MICA*002 versus ^FLAG^MICA*008 that were co-seeded and transfected with eGFP-only mRNA-LNPs (eGFP) or mRNA-LNPs containing a 1:1 molar ratio mixture of eGFP mRNA + indicated ORF6 ortholog mRNA for 24 h and then co-cultured with primary human NK cells for 24 h. Primary human NK cells from *n* = 5 healthy donors were used at an effector-to-target ratio of approximately 1:1. Survival was calculated as the percentage of live target cell counts after NK-cell co-culture relative to the live target cell counts without NK cells under the same transfection condition, as determined by flow cytometry. Bar graph shows aggregate percentage survival calculated for *n* = 5 biological replicates. (**A**, **D**) One-way ANOVA (**A**) or two-way ANOVA (**B**) was performed with correction for multiple comparisons. Bars and error bars indicate mean ± SD. Statistical significance is denoted as follows: **** *p* < 0.0001, *** *p* < 0.001, ** *p* < 0.01, * *p* < 0.05.

Of note, we investigated other potential drivers of NK-cell killing in the setting of ORF6 transfection, particularly changes in activating versus inhibitory NK-cell ligands. Loss of HLA class I is a known potent trigger of “missing self” NK-cell de-inhibition, with one recent study reporting that SARS-CoV-2 ORF6 downregulated HLA class I.^66^ Indeed, we found that all human and zoonotic ORF6 orthologs tested downregulated surface HLA class I (**Figure S3B**), a finding relevant to both NK cells and CD8^+^ T cells. As such, ORF6 exerts multiple immune-evasive functions, with MICA variation exerting a dominant effect on the final functional outcome (i.e., killing).

These findings indicate that variant-specific susceptibility of MICA to ORF6-mediated downregulation drives susceptibility to NK-cell killing. More broadly, they demonstrate that MICA*008, which has previously been shown to resist certain viral immunoevasins^20,45,67,68^ and exhibits worldwide presence with varying frequencies across human populations (**Figure S4**), can also resist immune evasion by sarbecoviral ORF6 proteins. Together, these results highlight a potentially protective effect of MICA*008 in sarbecoviral infection.

### SARS-CoV-2 infection susceptibility among *MICA*008* carriers in a highly exposed community cohort

Our previous data demonstrates that MICA*008 enhances NK-cell killing against SARS-CoV-2-infected cells. Given the role of NK cells as first line defense against viral infection, we investigated whether individuals possessing the *MICA*008* allele are less susceptible to SARS-CoV-2 infection. Prior studies identified MICA polymorphism as a risk factor for COVID-19 susceptibility and disease severity.^30,69^ In one study, individuals possessing *MICA*008* or other rare alleles containing a frameshift mutation that introduces an early stop codon and a GPI anchor (such as *MICA*023* and *MICA*028*; collectively termed *MICA*A5.1* alleles), showed a nonsignificant trend towards decreased COVID-19 disease severity and susceptibility.^30^ Building on these studies, we performed MICA genotyping in a highly exposed (i.e., high COVID-19 incidence) community cohort from Chelsea, Massachusetts acquired in the pre-vaccine era (April – Oct 2020) with documented clinical histories of symptomatic infection and serological testing for anti-SARS-CoV-2 nucleocapsid antibodies, indicating recent or prior infection (**Table S1** and **Figure 5A**).^70^

**Figure 5:**
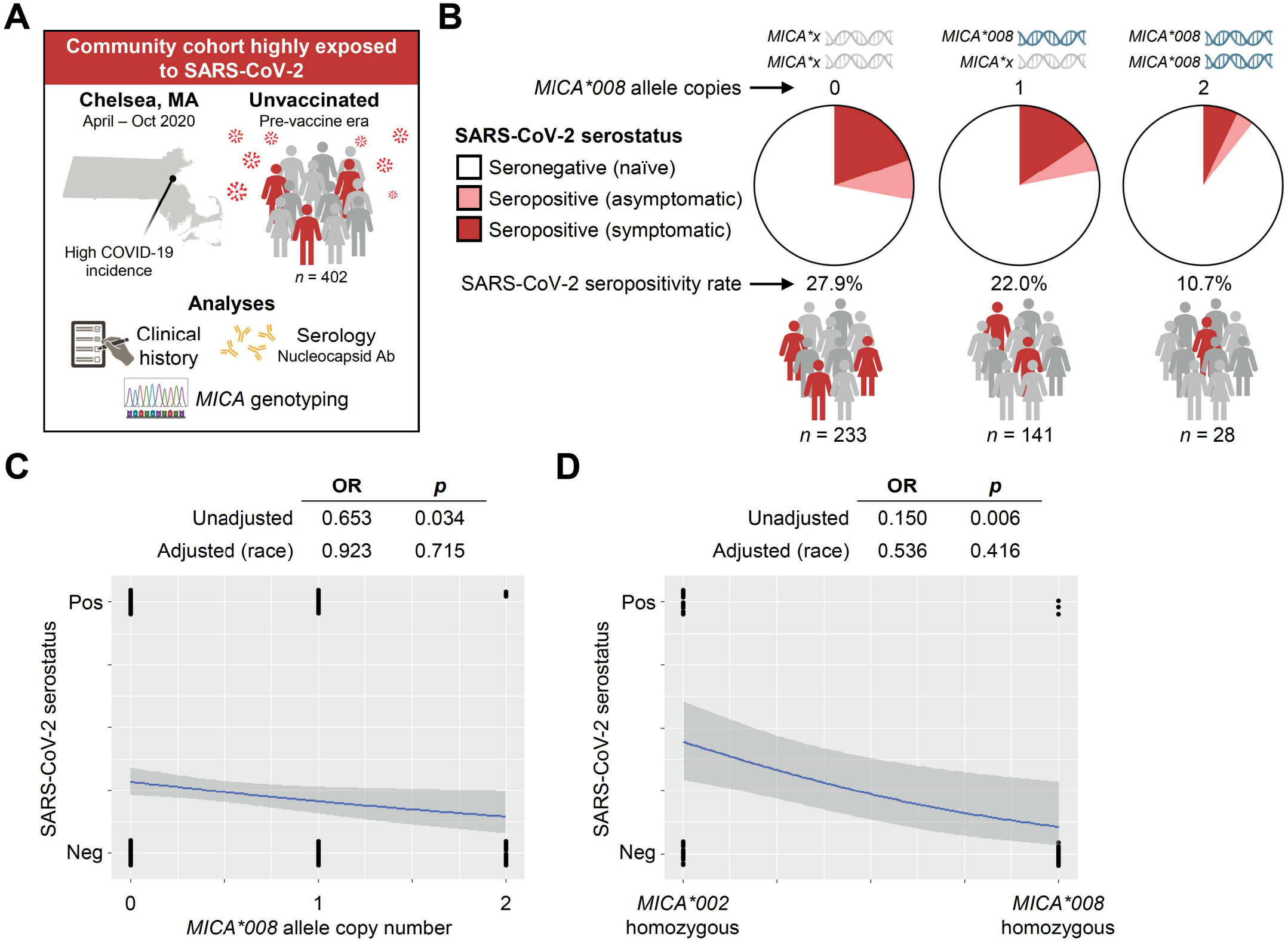
Relationship between *MICA*008* allele copy number and SARS-CoV-2 infection susceptibility in a highly exposed community cohort. (A) Schematic of the design and workflow of the community study with *n* = 402 unvaccinated individuals from Chelsea, Massachusetts at a time of high incidence of COVID-19 (April -October 2020; pre-vaccine era). Participants’ demographic information and COVID-19 clinical history were documented and blood samples were obtained for SARS-CoV-2 nucleocapsid antibody testing and *MICA* genotyping. (B) Pie charts showing the SARS-CoV-2 seropositivity rate among individuals carrying 0, 1, or 2 copies of the *MICA*008* allele. The proportions of symptomatic and asymptomatic individuals among seropositive individuals are shown. *MICA*x* denotes non-*MICA*008* alleles. (C) Logistic regression analysis showing relationship between *MICA*008* allele copy number and SARS-CoV-2 serostatus. (D) Logistic regression analysis showing relationship between *MICA*002* versus *MICA*008* homozygosity and SARS-CoV-2 serostatus. (**C**, **D**) Unadjusted and adjusted (for race) odds ratio (OR) and *p* value (two-sided) are shown.

Among this highly exposed community cohort (*n* = 402), SARS-CoV-2 seropositivity rates decreased with increasing *MICA*008* allele copy number: 27.5% (64/233) in non-carriers (*MICA*x*/*MICA*x*), 22.0% (31/141) in heterozygotes (*MICA*008*/*MICA*x*), and 10.7% (3/28) in homozygotes (*MICA*008*/*MICA*008*) (**Figure 5B**). Logistic regression analyses confirmed a significant association between *MICA*008* copy number and SARS-CoV-2 seronegativity (OR 0.653; *p* = 0.034) (**Figure 5C**). However, this association was no longer significant after adjustment for race (OR_adj_ 0.923; *p*_adj_ = 0.923), likely due in part to limited cohort size. Adjustment for age and sex was not performed, as neither variable was associated with SARS-CoV-2 serostatus in this cohort (**Figure S5A-B**). Conversely, higher allele copy number of *MICA*002*—the most sheddable MICA variant tested—trended toward higher SARS-CoV-2 seropositivity (**Figure S5C**). Interestingly, when comparing *MICA*002* homozygotes directly with *MICA*008* homozygotes, the association with SARS-CoV-2 seronegativity was more pronounced (OR 0.150; *p* = 0.006) (**Figure 5D**), though it similarly lost significance after adjustment for race (OR_adj_ 0.536; *p*_adj_ = 0.416) . This study was underpowered and larger cohort studies in highly exposed, immunologically naïve individuals will be needed to more definitively determine the effect of *MICA*008* genotype across diverse demographic groups. Nonetheless, these findings suggest that *MICA*008* is associated with reduced susceptibility to SARS-CoV-2 infection.

## Discussion

Downregulation of NKG2D ligands, including MICA, is a widespread immune evasion strategy employed by diverse viral pathogens, including SARS-CoV-2.^29,71^ Here, we show that the pan-sarbecoviral ORF6 accessory protein is both necessary and sufficient for MICA downregulation through upregulation of ADAM17 sheddase activity. Furthermore, we discover a common MICA variant with a unique GPI-anchored architecture that resists this viral immune evasion strategy, restores NK-cell killing in ORF6-expressing cells, and associates with reduced SARS-CoV-2 infection susceptibility. Together, these findings describe the mechanistic underpinnings of ORF6-driven MICA shedding and reveal a host genetic variant that modulates susceptibility to this mechanism of sarbecoviral immune evasion.

Although the evolutionary origin of ORF6 remains unclear, it lacks obvious orthologs outside sarbecoviruses, supporting the possibility that this accessory protein evolved to serve subgenus-specific immune evasion functions. Interestingly, we observed preserved, and potentially enhanced, MICA downregulation by recent SARS-CoV-2 variants, even those bearing a D61L mutation that has been shown to reduce ORF6 binding to the Nup98–Rae1 nuclear pore complex and attenuate STAT1 antagonism.^31,35^ This raises the possibility that NKG2D ligand downregulation and nuclear pore complex binding may be independent ORF6 activities. Furthermore, we also found that ORF6 orthologs from animal sarbecoviruses potently downregulated MICA in human cells and mediated evasion of killing by human NK cells. This preservation of function may be a facilitator of zoonotic spillover and highlights the evolutionary importance of ORF6-mediated NKG2D ligand downregulation for sarbecoviral infection and spread.

Our findings show that ORF6 alone enhances ADAM17 sheddase activity, providing a mechanism for MICA surface downregulation. Although upstream signaling pathways that trigger ADAM17 activity in this context remain to be discovered, we hypothesize that ORF6 may (*i*) trigger PKC activity that results in phosphatidylserine exposure and ADAM17 activation,^55,72,73^ (*ii*) engage MAPK-dependent pathways that increase ADAM17 activity by phosphorylation of ADAM17 and/or its regulatory proteins,^73–75^ or (*iii*) perturb the trafficking and maturation of ADAM17 through its association with membrane-bound organelles.^76^ Importantly, because ADAM17 can cleave multiple NKG2D ligands, including MICB and some ULBP family members, ORF6-mediated ADAM17 activation likely represents a broader mechanism of NKG2D ligand remodeling beyond MICA and an attractive therapeutic target. While we previously described use of 7C6 antibody as a potential immunotherapeutic avenue to inhibit shedding of MICA and MICB, these current findings suggest that pharmacologic inhibition of ADAM17 activity could block shedding of multiple NKG2D ligands. This may enhance immune recognition of sarbecovirus-infected cells by NKG2D-expressing cytotoxic immune cells, including NK cells and CD8^+^ T cells, and potentially provide therapeutic benefit to patients exposed to or diagnosed with a sarbecoviral infection.

*MICA*008* is the most prevalent *MICA* allele worldwide and has long occupied a distinctive position in host–pathogen immunogenetics and human evolution. *MICA*008* arose specifically in humans (and not other primates) from a single-nucleotide frameshift insertion that resulted in a premature stop codon and the acquisition of an atypical GPI anchor sequence.^67,77^ It is believed to have then been positively selected for by viral immune pressure.^20,78^ For example, HCMV and other primate CMV strains encode several immunoevasins (UL142, US18, and US20 in HCMV) that target TMD-containing MICA variants for degradation, but the GPI-anchored architecture of MICA*008 confers resistance to this mechanism.^68,79–83^ In response to the emergence of *MICA*008* among humans, HCMV is thought to have evolved viral immunoevasins, specifically US9 and UL147A, which are not found in other primate CMV strains, that downregulate MICA*008 by targeting its biosynthesis and maturation,^20,26^ further demonstrating bi-directional host–pathogen co-evolution.^20,78^ The present study reveals a fundamentally different basis for MICA downregulation and MICA*008 resistance in sarbecoviruses: rather than evading a viral protein that directly binds MICA, MICA*008 is intrinsically resistant to the host sheddase ADAM17 co-opted by sarbecoviral ORF6.

The mechanism by which MICA*008 is intrinsically resistant to ADAM17-mediated shedding is poorly understood. TMD-containing MICA variants possess a conserved α3-domain motif recognized by protein disulfide isomerase family A member 6 (PDIA6), which forms a transient disulfide bond with MICA and facilitates ADAM17 access to the membrane-proximal stalk cleavage site.^84,85^ Mature ADAM17 cleavage activity is sequestered within detergent-resistant membrane microdomains (lipid rafts)^86^ which TMD-containing MICA variants access through palmitoylation of two highly conserved cysteine residues in their cytoplasmic tail to enable ADAM17-mediated shedding.^87^ Paradoxically, MICA*008 retains both the conserved α3-domain motif recognized by PDIA6 and the membrane-proximal ADAM17 cleavage site (**Figure S2C**), and, like other GPI-anchored proteins, is highly enriched in lipid rafts.^67,88^ These features are expected to allow ADAM17 access and recognition, so why is MICA*008 resistant to ADAM17-mediated cleavage? The altered membrane architecture of MICA*008 imposed by its GPI anchor and the unique substrate recognition requirements of ADAM17 and PDIA6 may provide some insights. While ADAM17 recognizes and cleaves both TMD-containing substrates (e.g., TNF, CD16A, IL6R)^89–91^ and GPI-anchored substrates (e.g., CD16B)^92–97^, it is highly dependent on the accessibility, conformational state, and spatial presentation of the juxtamembrane cleavage-site of its target substrates.^98–100^ Furthermore, to the best of our knowledge, PDIA6 has only been described to act on TMD-containing substrates,^101,102^ and outside the unique scenario of forming a transient disulfide bond with MICA to facilitate ADAM17 cleavage, PDIA6 normally inhibits ADAM17 by catalyzing a disulfide-bond rearrangement within ADAM17 that switches it to a closed, catalytically inactive conformation.^99,103–106^ Consequently, although outside the scope of this study, we hypothesize that either the cleavage site of GPI-anchored MICA*008 no longer meets the accessibility, conformational, or spatial requirements for ADAM17 cleavage, or that PDIA6 is unable to engage MICA*008 to facilitate ADAM17-mediated cleavage.

Together with the present findings, these observations position *MICA*008* as a recurrent “resistant” allele in host–virus co-evolution. The demonstration that MICA*008 induces substantially greater NK-cell killing against sarbecoviral ORF6-expressing cells raises the possibility that *MICA*008* carriage may influence immune control of sarbecoviral infection. Indeed, our highly exposed community cohort study from the pre-vaccine era demonstrated an association between *MICA*008* copy number and reduced susceptibility to SARS-CoV-2, and prior studies also identified a non-significant trend between *MICA*008* and *MICA*008*-like alleles and decreased COVID-19 susceptibility and disease severity.^30^ Whether this translates into differences in disease severity or susceptibility to all sarbecoviruses at the population level has yet to be determined. Population studies indicate that *MICA*008* is one of the most frequent *MICA* alleles worldwide, with *MICA*008* frequencies being generally higher in European populations and non-indigenous populations in the Americas, but lower in Asia and almost absent in indigenous populations of the Americas (**Figure S4**).^107–114^ Ecological studies identify regions of Southeast Asia as major hotspots for sarbecovirus spillover, driven by the distribution of reservoir hosts, habitat fragmentation, and human-animal interface intensity.^115–118^ Our data raise the possibility that population differences in *MICA* allele composition could also influence the impact of sarbecoviral immune evasion and future spillover, particularly in regions where *MICA*008* frequencies are low and zoonotic sarbecovirus diversity is high. However, a potential relationship between regional *MICA*008* frequencies and spillover risk, disease severity, or outbreak magnitude remains hypothetical, but still an important question for future geographically-informed genetic association studies.

In conclusion, our study identifies human MICA polymorphism as a previously unrecognized determinant of antiviral NK-cell immunity against SARS-CoV-2 and related sarbecoviruses. By uncovering this pan-sarbecoviral immune evasion mechanism mediated by ORF6 and its varied impact based on MICA genotype, we provide a mechanistic foundation for therapeutic interventions aimed at preserving immune surveillance in genetically susceptible individuals and enhancing pandemic preparedness against future sarbecoviral outbreaks.

### Limitations of the study

Several limitations should be considered when interpreting this study. Firstly, the study was performed largely in A549 cells, a lung alveolar epithelial carcinoma cell line,^119^ overexpressing ACE2 and/or TMPRSS2. Although A549-derived models are widely used for SARS-CoV-2 studies and support live-virus infection,^32,34,35,120–125^ these may not fully reflect the biology of primary human airway or alveolar epithelial cells, including basal MICA regulation, metalloproteinase activity, and antiviral signaling. However, our prior work shows protein expression of MICA and transcript expression of ADAM17 and other metalloproteinases in SARS-CoV-2-infected human lung xenograft tissue in NSG-L mice,^29^ suggesting physiologic relevancy of our findings.

Secondly, many of the variant-comparative experiments relied on ^FLAG^MICA overexpression and mRNA-based ORF6 expression systems. These approaches were necessary to enable accurate measurements of variant-specific susceptibility and domain-swapped MICA constructs, especially given the varying reactivity of MICA variants to available MICA antibodies. However, due to constitutive expression, this system may not reflect the magnitude of modulation that occurs physiologically and is not able to recapitulate transcriptional regulation of MICA by stress signaling or innate sensing. Nonetheless, experiments measuring endogenous MICA in the setting of live-virus infection revealed similar findings to those seen with ^FLAG^MICA-expressing cells.

Thirdly, while the data identify ADAM17 as the principal mediator of ORF6-induced MICA shedding, the upstream molecular mechanism by which ORF6 enhances ADAM17 activity remains to be elucidated. While ORF6 is known to inhibit the nuclear pore complex^35–38^ and associate with organellar membranes,^76,126,127^ it is unclear if ORF6 requires these functions to activate ADAM17 and if it does so by altering membrane trafficking, triggering cell signaling (e.g., PKC/MAPK pathways), or other host pathways.

Finally, our highly exposed community cohort study from the pre-vaccine era was underpowered to determine if *MICA*008* carriage alters susceptibility to SARS-CoV-2 infection when accounting for race, the latter of which was self-reported and not determined by ancestry-informative SNP analysis. Currently, it would be difficult to identify a cohort that performs random sampling in a high-incidence area where pre-existing immunity does not exist. Furthermore, it is not known how *MICA*008* affects infection susceptibility, disease severity, or transmission among humans for other sarbecoviruses. As such, a connection between *MICA*008* population frequencies and geographic areas of high sarbecovirus spillover risk remains highly speculative.

## Acknowledgements

The authors graciously thank Raymond Alvarado Quinones (Yale University), Maria Cecilia Ramiro Talarico (University of Campinas), Marcella R. Cardoso (Massachusetts General Hospital), Eric Grewal (Massachusetts General Hospital), and Katharina Schiering, Tom Kraus, Annika Zaayenga, Timo Trenkner, and Maya Beiersdorfer (Institute for Infection and Vaccine Development, University Medical Center Hamburg-Eppendorf) for scientific and technical support and insightful discussions. The authors would also like to thank Michael Waring, Kat Folz-Donahue, and Nathalie Bonheur of the Ragon Institute Flow Cytometry Core for expert technical support. We would like to thank all study staff and participants of the Return to Chelsea study as well as the City of Chelsea for their gracious collaborative efforts during the COVID-19 pandemic. A.H. was supported by funding from the Federal Ministry of Research, Technology and Space (01KI2110), by the German Center for Infection Research (DZIF) and received funding from the Deutsche Forschungsgemeinschaft (DFG, German Research Foundation) – SFB 1648/1 2024–512741711. W.F.G.-B. is supported by Ragon Institute of Mass General, MIT, and Harvard and Department of Pathology at Massachusetts General Hospital. The Ragon BSL3 laboratory is supported by the Harvard CFAR (P30AI060354) and the Massachusetts Consortium on Pathogen Readiness (MassCPR). This project has been funded in whole or in part with federal funds from the Frederick National Laboratory for Cancer Research, under Contract No. 75N91019D00024. The content of this publication does not necessarily reflect the views or policies of the Department of Health and Human Services, nor does mention of trade names, commercial products, or organizations imply endorsement by the U.S. Government. This Research was supported in part by the Intramural Research Program of the NIH, Frederick National Lab, Center for Cancer Research.

## Author contributions

W.F.G.-B., J.B., Y.C., and J.A.H. designed the experiments. C.-M.S. and M.S. created SARS-CoV-2 ΔORF6 mutant and contributed to experimental design. O.T.G. and J.B. performed BSL3 live virus experiments and provided key input for BSL2 live virus experiments. Y.C., J.A.H., M.R.L., O.T.G., J.B., and W.F.G.-B. carried out experiments. A.D.N. performed global MIC polymorphism analysis. M.V. and M.C. performed MICA genotyping and association analyses. A.J.I., V.N., and W.F.G.B., conducted and led the COVID-19 community seroprevalence study with help from all study staff. A.H., M.C., A.K.B., M.V., B.W., A.B.B., and U.B. provided key discussions and input into experimental design and analyses. Y.C., J.A.H., W.F.G.-B., and J.B. wrote the paper with contributions from all authors.

## Materials & Methods

### Cell lines and culture conditions

HEK293T (ATCC), HeLa (ATCC), HCT116 (ATCC), VeroE6 (ATCC), VeroE6-ACE2-TMPRSS2 (VAT; BEI Resources; previously described in literature^128^), A549 (ATCC), A549-ACE2 (BEI Resources), and A549-ACE2-TMPRSS2 (AAT; generated in this study) cell lines were cultured in D10 media, which consisted of Advanced DMEM (Gibco) supplemented with 10% fetal bovine serum (FBS) (Avantor), 2 mM GlutaMAX (Life Technologies), and 100 μg/mL of primocin (Invivogen). A549-ACE2-^FLAG^MICA cell lines and HEK293T-^FLAG^MICA cell lines generated in this study were cultured in D10 media containing 1 μg/mL puromycin. All cells were cultured at 37°C/5% CO_2_.

### Generation and validation of ^FLAG^MICA-transduced cell lines

MICA variant protein sequences (*001, *002, *004, and *008) were obtained from the IPD-IMGT/HLA database^129^ and were modified to contain an N-terminal FLAG tag (DYKDDDDK sequence) after the signal peptide. Tail-swap constructs designed were ^FLAG^MICA*002e/*008t, which is ^FLAG^MICA*002 with the tail of MICA*008 that mediates GPI anchoring, and ^FLAG^MICA*008e/*002t, which is ^FLAG^MICA*008 with the transmembrane domain of MICA*002. Codon-optimized gene constructs were ordered (IDT) and cloned into a lentiviral plasmid vector containing IRES-driven puromycin resistance. To generate lentivirus, HEK293T cells were co-transfected the ^FLAG^MICA-encoding lentiviral plasmid vector, a VSV-G envelope vector (pMD2.G; Addgene), and an HIV-1 gag-pol packaging vector (psPAX2; obtained from NIH AIDS Reagent Program) using Lipofectamine 3000 (Invitrogen). Lentivirus-containing supernatants were harvested 48 h after transfection and used to transduce A549-ACE2 and HEK293T cells. Approximately 72 h after transduction, transduced cells were stained with anti-FLAG(DYKDDDDK)-APC (BioLegend) and FLAG^+^ cells were sorted on Sony Sorter SH800 before continued culture in D10 containing 1 μg/mL puromycin. Expression of ^FLAG^MICA constructs was checked via flow cytometry by surface staining with the following antibodies: FLAG (DYKDDDDK)-APC (BioLegend, clone L5), MICA/MICB-APC (BioLegend, clone 6D4), MICA-APC (R&D Systems, clone 159227), and NKG2D-Fc fusion protein (R&D Systems). NKG2D-Fc (R&D) was complexed at a 2:1 molar ratio with protein A-Alexa Fluor 647 (Invitrogen) and incubated for 10 min at room temperature before adding to cells for surface staining.

### Generation and validation of A549-ACE2-TMPRSS2 (AAT) cell line

Lentiviral plasmid vectors (generously gifted by Alejandro Balazs, Ragon Institute of Mass General, MIT, and Harvard) encoding human ACE2 (pHAGE2-EF1aInt-ACE2-W) and human TMPRSS2 (pHAGE2-EF1aInt-TMPRSS2-W) were used to make lentivirus (as described above) co-transfected into HEK293T cells along with a VSV-G envelope vector (pMD2.G), and an HIV-1 gag-pol packaging vector (psPAX2) using Lipofectamine 3000. Lentivirus-containing supernatants were harvested 48 h after transfection and used to transduce A549 cells. Approximately 72 h after transduction, transduced cells were stained with anti-TMPRSS2-PE (BioLegend) and rabbit anti-human ACE2 (Sino Biological) as primary antibody followed by anti-rabbit IgG-AF488 (Biolegend) secondary antibody. ACE2^+^ and TMPRSS2^+^ double-positive cells were sorted on Sony Sorter SH800 before expansion in D10. The surface expression of ACE2 and TMPRSS2 was periodically validated on A549-ACE2-TMPRSS2 cells via flow cytometry using the aforementioned antibodies for staining.

### Live SARS-CoV-2 viruses

Wild-type SARS-CoV-2 (D614G) and ΔORF6 SARS-CoV-2 viruses were a gift from Mohsan Saeed and Chia-Ming Su (Boston University). Omicron variants were obtained through BEI Resources, NIAID, NIH: SARS-CoV-2 isolate hCoV-19/USA/COR-22-063113/2022 (BA.5), contributed by Dr. Richard J. Webby, SARS-CoV-2 isolate hCoV-19/USA/MD-HP40900/2022 (XBB.1.5) contributed by Dr. Andrew S. Pekosz, SARS-CoV-2 isolate hCoV-19/USA/New York/PV96109/2023 (JN.1), and SARS-CoV-2 isolate hCoV-19/USA/NJ-GBW-GKISBBBB88291/2024 (KP.3). Omicron subvariant XFG was clinically isolated from a COVID-19 patient in October 2025 at Massachusetts General Hospital, and was gifted from Julie Boucau and Owen Glover (Ragon Institute of Mass General, MIT, and Harvard).

### SARS-CoV-2 virus expansion

Live virus experiments were conducted in the Ragon Institute Biosafety Level 3 (BSL3) or Biosafety Level 2 (BSL2) laboratory; all experiments were performed in accordance with protocols approved by the Mass General Brigham Institutional Biosafety Committee. VeroE6 or VAT cells were grown to 90– 100% confluency in T75 flasks and had media exchanged for D2 media consisting of Advanced DMEM supplemented with 2% FBS, 2 mM GlutaMAX, 100 μg/mL of primocin, and 10 mM HEPES (Thermo Fisher Scientific) before inoculating with viral stocks. Inoculated cells were incubated for 1 hour with gentle shaking, after which media was replaced with fresh D2 media before another 48–72 hour incubation with regular monitoring. When 100% cytopathic effect was observed, virus-containing supernatants were collected and were centrifuged to pellet cell debris. Cell-free supernatants containing virus were collected, aliquoted, and frozen at –80°C.

### SARS-CoV-2 virus infection

A549-ACE2 and AAT cells were seeded in flat-bottom 96-well plates at a density of 25,000 or 40,000 cells/well depending on the experiment, and incubated overnight to allow attachment. Cells were subsequently infected by replacing culture media with D2 media containing virus, spinfecting (1 hour, 1,000 × *g*, 37°C), and incubating overnight before replacing media. Infected cells were incubated for 48 h before proceeding to subsequent experiments.

### *In-vitro* transcription of ORF6 ortholog mRNA

Sequences of ORF6 protein from SARS-CoV-2 (Wuhan-Hu-1, GenBank: YP_009724394), which has an identical sequence to bat-derived SARS-CoV-2-like RaTG13 (GenBank: QHR63304); bat-derived SARS-CoV-2-related ZXC21 (GenBank: AVP78046); pangolin-derived SARS-CoV-2-related GX-P5L (GenBank: QIA48636); civet-derived SARS-CoV SZ3 (GenBank: AY304486.1 and ^63^), which has an identical sequence to human-derived SARS-CoV Tor2 (GenBank: YP_009825056); and bat-derived SARS-CoV-related WIV-1 (GenBank: AGZ48837) were codon optimized and ordered as gene constructs (IDT). All ORF6 ortholog gene constructs were cloned into a plasmid vector and subsequently PCR-amplified with primers that incorporated a T7 promoter on the 5’ end and a poly-A tail (A60) on the 3’ end. Purified PCR products were verified by sequencing (Plasmidsaurus). *In vitro* transcription (IVT) was performed on PCR products using HiScribe T7 High Yield RNA Synthesis Kit (New England Biolabs) according to manufacturer’s instructions with co-transcriptional capping using CleanCap® Reagent AG (TriLink Biotechnologies). To reduce immunogenicity, uridine-5′-triphosphate was 100% substituted with 5-methoxyuridine-5’-triphosphate (TriLink Biotechnologies). RNA products were treated with RNase-free DNase I (New England Biolabs) and purified using the Monarch RNA cleanup kit (NEB) per manufacturer’s protocol. Purified mRNA of ORF6 orthologs were diluted to 50 ng/µL final concentration, and stored aliquots at –80°C until transfection.

### ORF6 mRNA-lipid nanoparticle (LNP) transfection

A549, A549-ACE2, and A549-ACE2-^FLAG^MICA cells were seeded in flat-bottom 96-well plates at a density of 25,000 or 40,000 cells/well depending on the experiment; HEK293T, HeLa and HCT116 cells at 30,000 cells/well in 100 µL/well of media and incubated overnight to allow attachment. Cells were transfected with mRNA-LNPs using Lipofectamine MessengerMax (Invitrogen) and equal quantities of IVT ORF6 mRNA and eGFP mRNA (TriLink Biotechnologies) or eGFP mRNA alone. Cell culture media was exchanged with fresh D10 media at 12 h post-transfection, and subsequent cell harvesting and analyses were performed at 36–48 h post-transfection.

### Treatment with inhibitors

#### Live virus infection

Inhibitors at the indicated concentrations were added to SARS-CoV-2-infected cell cultures at 24 h post-infection before harvesting and analyzing cells at 48 h post-infection. The following inhibitors were used: 7C6, a monoclonal antibody that inhibits MICA/MICB shedding by binding the α3 subunit and blocking its proteolytic cleavage site, which was generously provided by Kai Wucherpfennig (Dana Farber Cancer Institute) as a mouse IgG2a isotype; MG-132 (Fisher Scientific), a proteasome inhibitor; and concanamycin A (Fisher Scientific), a lysosomal acidification inhibitor.

#### mRNA-LNP transfection

Inhibitors at the indicated concentrations were added to mRNA-LNP transfected cell cultures at the time of transfection and re-added during media exchange at 12 h post-transfection before harvesting and analyzing cells at 36 h post-infection. The following inhibitors were used: batimastat (Tocris), a pan-metalloproteinase inhibitor; GI254023X (MedChemExpress), a selective inhibitor of ADAM10 with weak ADAM17 inhibition activity; and an anti-ADAM17 monoclonal antibody, (Millipore Sigma, clone D1(A12)) that very specifically inhibits the catalytic function of ADAM17.

### Flow cytometry staining

At the end of each indicated experimental protocol, cells were washed with phosphate-buffered saline (PBS; Corning) and detached with TrypLE Express Enzyme (Thermo Fisher Scientific). Cells were then stained with Live/Dead Fixable Blue (Invitrogen) prior to surface antibody staining. The following antibodies were used for flow cytometry staining, depending on the experiment: FLAG (DYKDDDDK)-APC, MICA/MICB-APC, CD317/BST2/tetherin-PE (BioLegend, clone RS38E), HLA-A,B,C (pan-HLA-I)-SparkUV387 (BioLegend, clone W6/32), and ADAM10-APC (BioLegend, clone SHM14). For surface staining of ADAM17, cells were stained with anti-ADAM17 primary antibody (Millipore Sigma, clone D1(A12)), followed by secondary staining with anti-human IgG-PE (Invitrogen). Stained cells were then fixed with BD Cytofix/Cytoperm fixation solution (BD Biosciences). For experiments involving live-virus infection, fixed cells were also permeabilized with BD Perm/Wash Buffer (BD Biosciences), followed by intracellular staining for SARS-CoV-2 nucleocapsid using anti-SARS-CoV-2 nucleocapsid antibody (BioLegend) conjugated to Alexa Fluor 488 using the Alexa Fluor 488 Antibody Labeling Kit (Thermo Fisher) according to the manufacturer’s instructions. Stained cells were then washed and resuspended in FACS buffer consisting of PBS with 2% FBS and 2 mM EDTA (Sigma-Aldrich) before flow cytometric analysis.

### ADAM17 fluorescent substrate assay

At 36 h mRNA-LNP transfection and batimastat treatment of A549-ACE2 cells, culture medium was discarded and replaced with PBS containing 100 μM ADAM17 fluorogenic substrate (MedChemExpress), in the presence or absence of batimastat. Fluorescence was measured on a microplate reader (Molecular Devices, SpectraMax iD3) at 2-min intervals for 5 h using an excitation wavelength of 336 nm and an emission wavelength of 490 nm. Substrate cleavage activity was quantified as the slope of fluorescence increased between 45 and 75 min after substrate addition and normalized to the number of cells per well, as determined by flow cytometric cell counting from a replicate plate.

### ADAM17 activation-induced MICA shedding assay

HEK293T-^FLAG^MICA*002 and HEK293T-^FLAG^MICA*008 cells were seeded in a flat-bottom 96-well plate at a density of 30,000 cells/well and incubated overnight to allow attachment. Cells were treated with 5 µg/mL brefeldin A (BioLegend) for 2 h, followed by 1 h treatment with (1) brefeldin A only (5 µg/mL), (2) PMA (50 ng/mL) and ionomycin (1 µg/mL) (BioLegend) with brefeldin A, or (3) batimastat (10 µM), PMA/ionomycin with brefeldin A. After the 1 h incubation, cells were immediately harvested for downstream surface staining and flow cytometric analysis.

### Human samples and ethics

Leukocyte-enriched whole blood was obtained from anonymous healthy blood donors (*n* = 5) from Massachusetts General Hospital Kraft Family Blood Donor Center with approval from the Mass General Brigham Institutional Review Board (Protocol# 2022P000699). Human samples from Chelsea, Massachusetts (*n* = 402) were obtained from April to October 2020 together with self-reported demographic information and relevant COVID-19 history and symptomatology with approval from the Mass General Brigham Institutional Review Board (Protocol# 2020P001081). Data were anonymized to protect participant confidentiality.

### Isolation and use of primary human NK cells

We isolated primary human NK cells from leukocyte-enriched whole blood from healthy blood donors. Leukocyte-enriched whole blood was treated with the RosetteSep Human NK-cell enrichment cocktail (Stemcell Technologies) per manufacturer’s protocols. Treated blood was diluted 1:1 with 1X PBS and underwent density gradient centrifugation with Lymphocyte Separation Medium (Corning). NK cells were isolated, washed, and frozen down in aliquots of 5 ⁢x 10^6^ cells in 500 µL freezing medium, which consisted of 10% DMSO (Thermo Fisher Scientific) in pure FBS. One day prior to experiments, NK cells were thawed and seeded into flat-bottom 24-well plate at 5 ⁢x 10^6^ cells/well in 1 mL of primary NK cell media, which consists of Advanced RPMI-1640 (Gibco) containing 10% FBS, 10% human serum (Sigma-Aldrich), 2 mM GlutaMAX, 2 mM N-acetyl cysteine (Sigma-Aldrich), and 50 U/mL of IL-2 (R&D Systems). The plate was placed tilted and incubated overnight to rest cells before using for experiments.

### NK-cell competitive killing assay

A549-ACE2-^FLAG^MICA*002 and A549-ACE2-^FLAG^MICA*008 cells were labeled with Cell Proliferation Dye eFluor 670 (Thermo Fisher) and CellTrace Violet (Thermo Fisher), respectively, and mixed at approximately 1:1 ratio before seeding in a flat-bottom 96-well plate at a density of 40,000/well and incubating overnight to allow attachment. Cells were then transfected with mRNA-LNPs of ORF6 orthologs or eGFP alone. At 24 h post-transfection, overnight-rested primary NK cells from *n* = 5 donors were added at 50,000 cells/well were added and the plate was centrifuged at a low speed and low acceleration/deceleration to settle NK cells on A549-ACE2-^FLAG^MICA monolayer. After 24 h of effector–target co-culture, cells were harvested with TrypLE and resuspended in FACS buffer containing 100 nM of DAPI (4’,6-Diamidino-2-Phenylindole, Dilactate) (BioLegend) prior to proceeding to flow cytometric analysis.

### Flow cytometry

Flow cytometry was performed on BD FACSymphony A5 flow cytometer with BD FACSDiva Software v.8.0.1. Analysis was performed on FlowJo software v10.10.0.

### *MICA* genotyping

*MICA* typing was performed on genomic DNA extracted from peripheral blood mononuclear cells using targeted next-generation sequencing. Briefly, *MICA* exons 2, 3, 4, and 5 were PCR-amplified using gene-specific primers and sequences on the Illumina MiSeq platform. *MICA* alleles were identified using Omixon HLA Explore software.

### Quantification and statistical analysis

Data analysis, visualization, and statistical analysis were performed using JMP Pro v16.1.0 and GraphPad Prism v10.1.1. The world map was generated in RStudio. To assess the impact of *MICA* genotype on SARS-CoV-2 serostatus, logistic regressions were performed in R v4.5.2 using the glm() function with a binomial family and logit link. Because age and sex were not significantly associated with SARS-CoV-2 serostatus, regressions were adjusted only for race/ethnicity. Associations were visualized in RStudio using the ggplot2 library.

---

**Figure S1:**
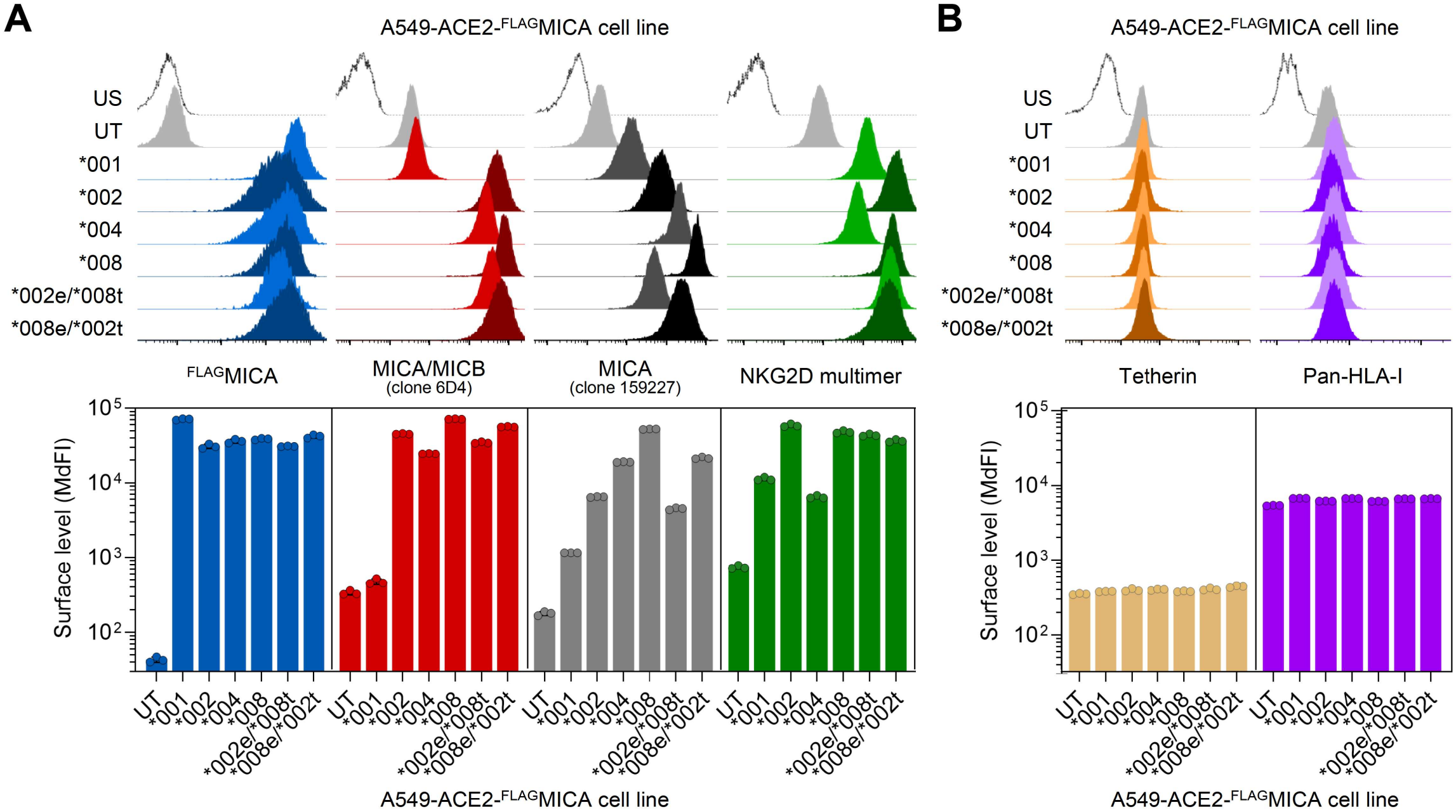
Surface expression profile and NKG2D binding characterization of A549-ACE2 cells expressing ^FLAG^MICA constructs. (A) Flow cytometric analysis of surface marker expressions in A549-ACE2 cells transduced with FLAG-tagged MICA variants and tail-swap constructs. Staining with anti-FLAG, anti-MICA/MICB (clone 6D4), and anti-MICA (clone 159227) was used to assess expression of ^FLAG^MICA. A soluble NKG2D multimer consisting of a recombinant Fc-tagged NKG2D protein complexed with fluorescently-tagged protein A was used to assess ^FLAG^MICA binding to NKG2D. (B) Flow cytometric analysis of surface expression of tetherin and pan-HLA class I (Pan-HLA-I) as controls in A549-ACE2-^FLAG^MICA cells. (**A**, **B**) Representative flow histograms (upper panel) and bar graphs (lower panel) are shown with bars indicating average MdFI of unstained cells (US), stained untransduced cells (UT), and stained cells transduced with the indicated ^FLAG^MICA constructs.

**Figure S2:**
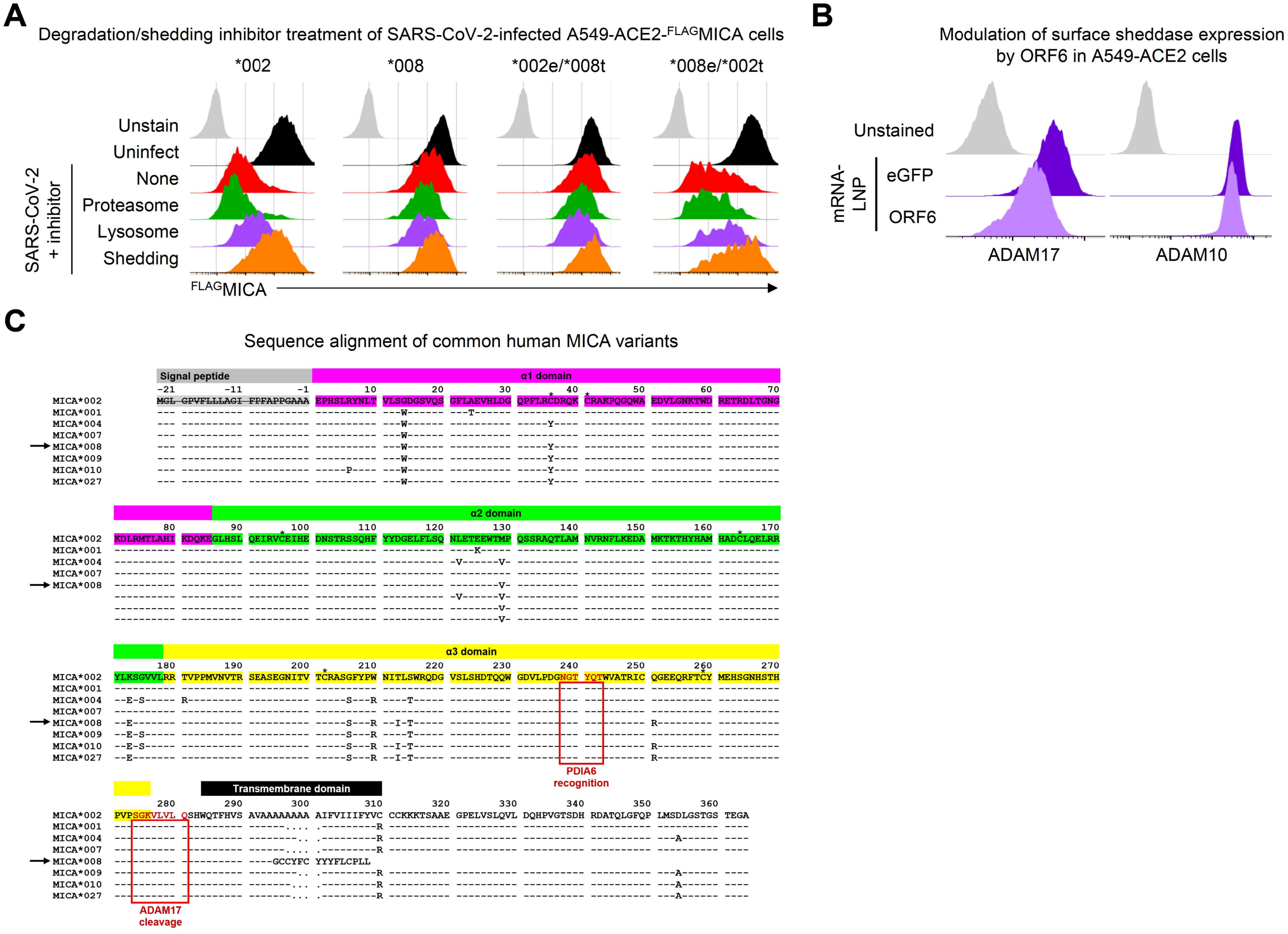
SARS-CoV-2 induces downregulation of susceptible MICA variants via shedding. (A) Flow cytometric analysis of surface ^FLAG^MICA expression in A549-ACE2-^FLAG^MICA cell lines infected with live SARS-CoV-2, and treated with respective inhibitors at 24 h post-infection: (1) media (none), (2) MG-132 (10 μM), a proteasome inhibitor (proteasome), (3) concanamycin A (1 μM), a lysosome inhibitor (lysosome), (4) 7C6 (25 μg/mL), a monoclonal antibody that blocks MICA shedding (shedding). Representative histograms show expressions compared to unstained (Unstain) and uninfected (Uninfect) cells. (B) Flow cytometric analysis of surface expression of ADAM17 and ADAM10 in A549-ACE2 cells transfected with eGFP-only mRNA-LNPs (eGFP) or ORF6 + eGFP mRNA-LNPs (ORF6) at 36 h post-transfection, shown by histograms representative of *n* = 3 replicates. (C) Protein sequence alignment of common MICA variants. Amino acid sequences of common MICA variants were obtained from the IPD-IMGT/HLA database. The GPI-anchored MICA*008 is pointed by the black arrow; the putative PDIA6 recognition site and ADAM17 cleavage site are labeled in red; the cysteine residues are indicated under an asterisk.

**Figure S3:**
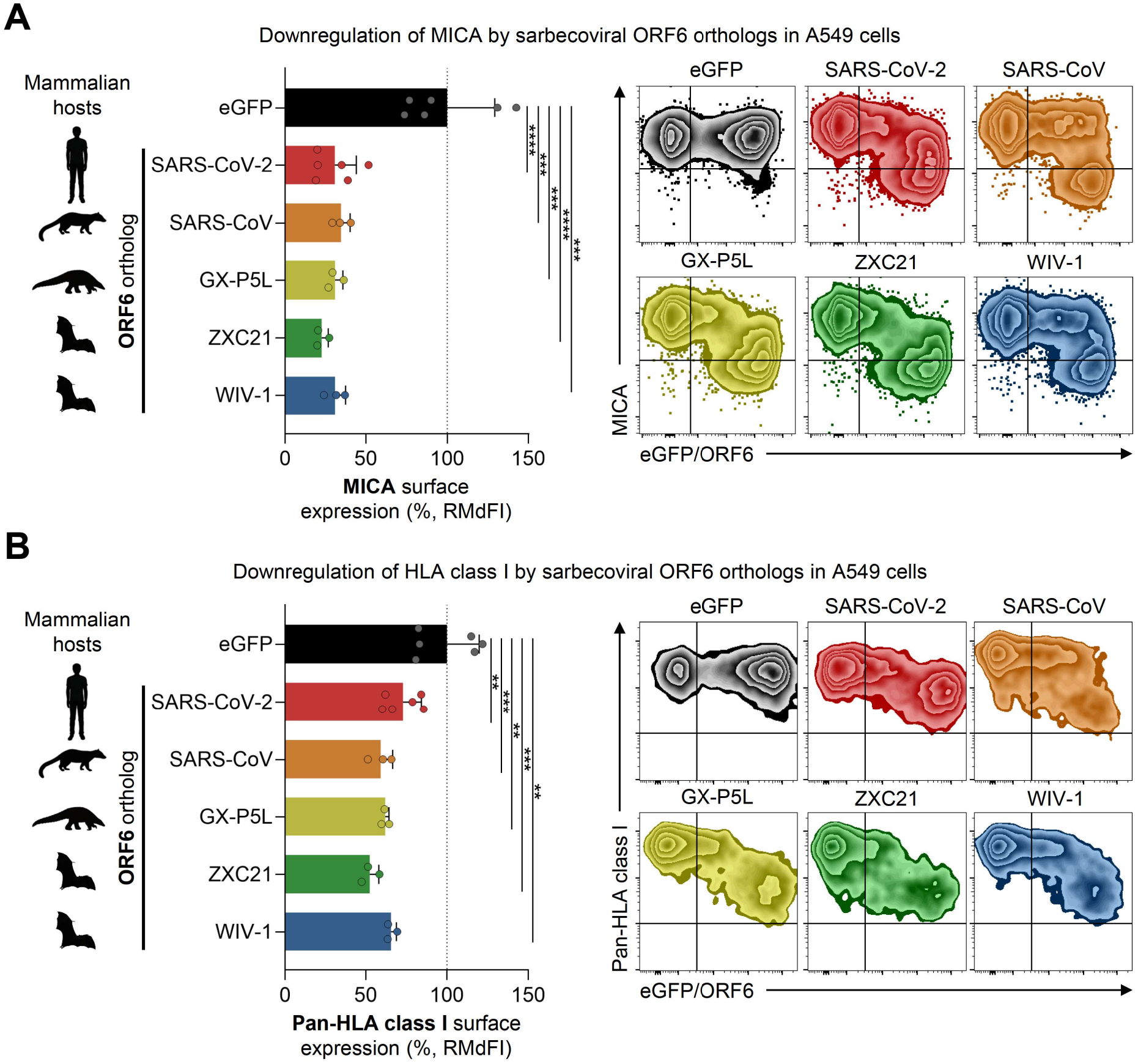
Modulation of endogenous MICA and HLA class I by sarbecoviral ORF6 orthologs. Flow cytometric analysis of (**A**) MICA expression and (**B**) HLA class I (Pan-HLA-I) expression in in WT A549 cells transfected with mRNA-LNPs of either eGFP mRNA alone (eGFP) or a 1:1 molar ratio mixture of eGFP and indicated ORF6 orthologs at 36 h post-transfection. Representative flow cytometry plots show surface (**A**) MICA and (**B**) Pan-HLA-I staining of cells transfected with indicated mRNA. Bar graph shows aggregate RMdFI calculated as a percentage for *n* = 6 and *n* = 3 technical replicates. One-way ANOVA (ordinary) was performed with correction for multiple comparisons, statistical significance is denoted as follows: *** *p* < 0.001, ** *p* < 0.01. Bars and error bars indicate mean ± SD.

**Figure S4:**
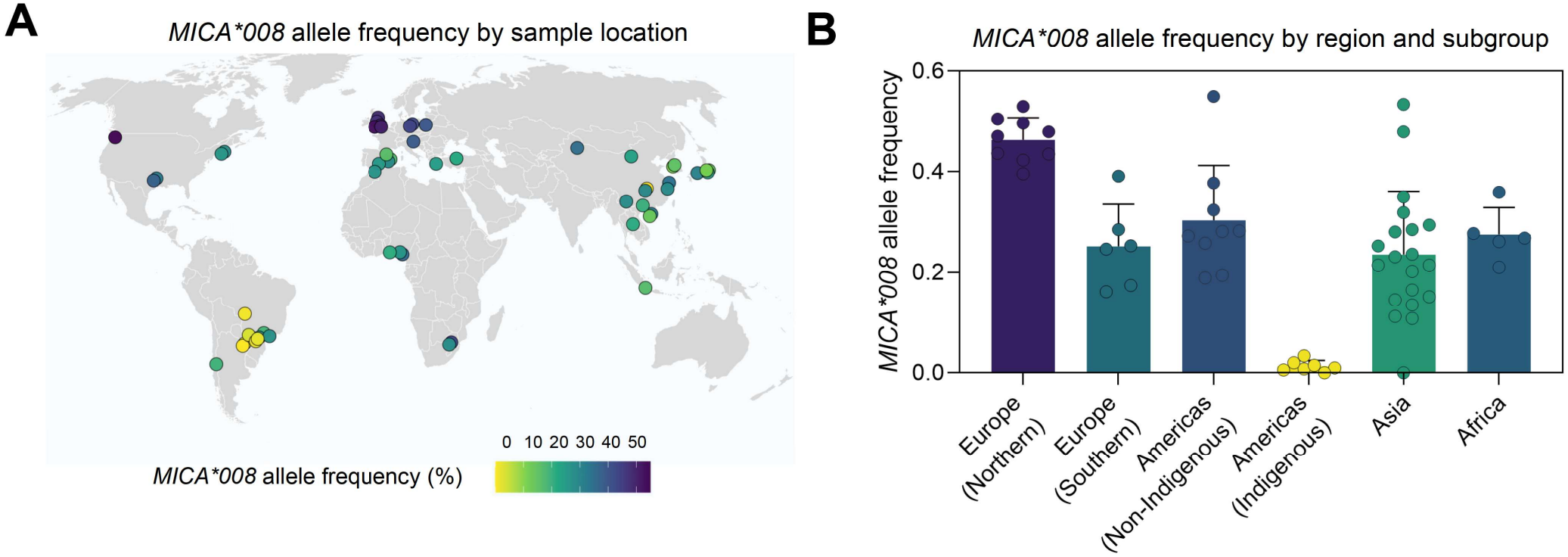
*MICA*008* allele frequencies across populations worldwide. (A) *MICA*008* allele frequency of population cohorts from around the world plotted as individual dots on a world map at respective sampling locations. Dot color represents sample-specific *MICA*008* frequency and overlapping points are jittered on the world map (generated by R studio). *MICA*008* allele frequencies of sample populations were obtained from the Allele Frequency Net Database (<u>allelefrequencies.net</u>) and individual studies as cited in the text. One sample from Japan and one sample from Indonesia reported frequencies of *MICA*A5.1*, which comprises *MICA*008* but may include other rare GPI-anchored *MICA* alleles such as *MICA*023* and *MICA*028*. (B) *MICA*008* allele frequencies among population cohorts grouped by region (and population in the case of Americas).

**Figure S5:**
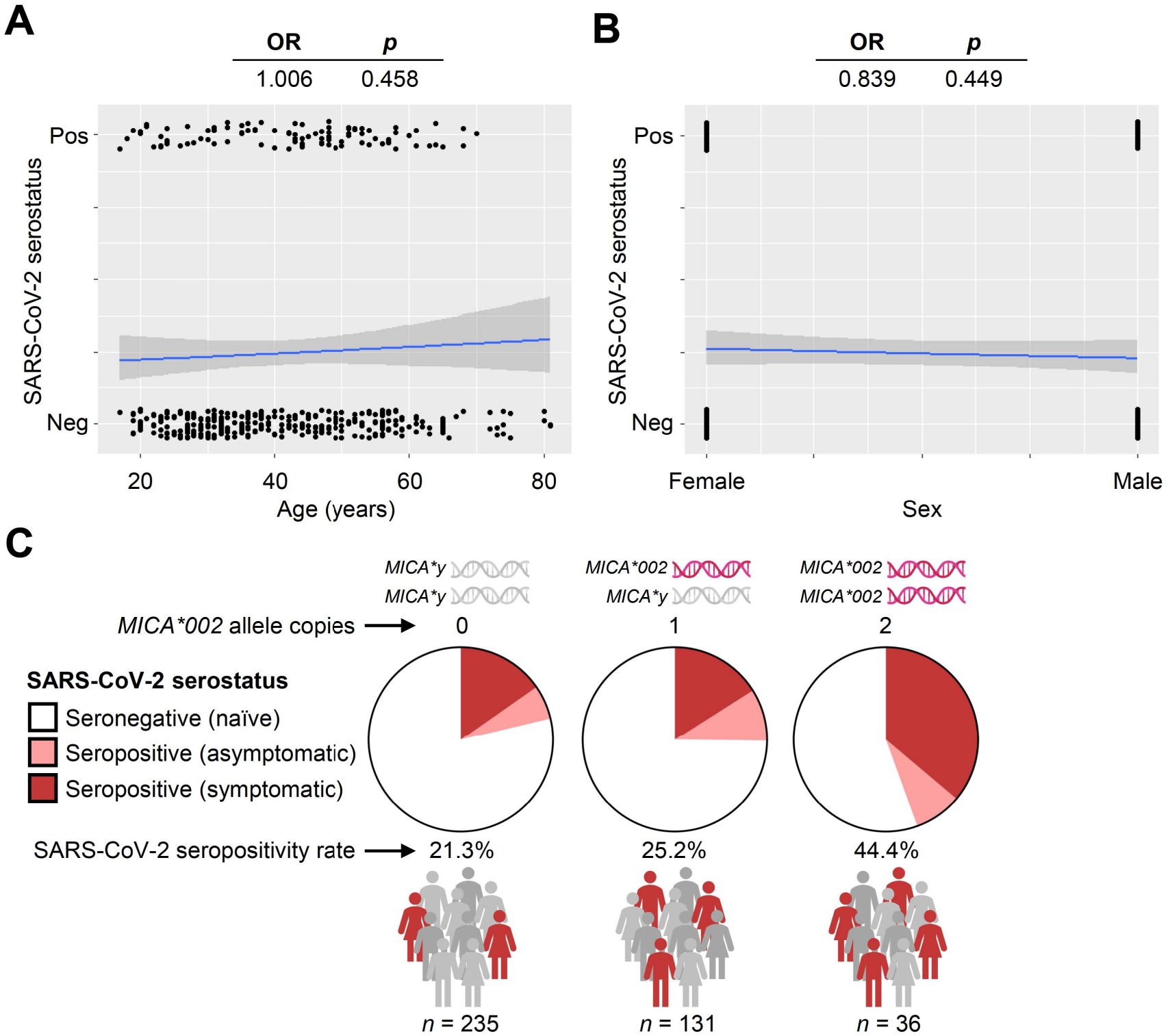
Relationship of age, sex, and *MICA*002* allele copy number with SARS-CoV-2 infection susceptibility in a highly exposed community cohort. (**A**, **B**) Logistic regression analysis between age (**A**) or sex (**B**) versus SARS-CoV-2 serostatus; odds ratio (OR) and *p* value are shown. (C) Pie charts showing the SARS-CoV-2 seropositivity rate among individuals carrying 0, 1, or 2 copies of *MICA*002*. The proportions of symptomatic and asymptomatic individuals among seropositive individuals are shown. *MICA*y* denotes non-*MICA*002* alleles.

**Table S1:** Demographic information, *MICA*008* allele copy number, and COVID-19 symptom history of SARS-CoV-2 seropositive and seronegative individuals in a highly exposed community cohort. Table shows demographic information, *MICA*008* allele copy number, SARS-CoV-2 serostatus, and history of symptomatic COVID-19 of participants screened from a community cohort with a high incidence of COVID-19 in Chelsea, Massachusetts from April – October 2020 (pre-vaccine era).^70^

| **Chelsea Cohort** | **SARS-CoV-2 seropositive** | **SARS-CoV-2 seronegative** |
|---|---|---|
| **Total** (*n*) | **99** | **303** |
| **Demographics** |  |  |
| Age (y) (median, range) | 44 (17 – 70) | 38 (17 – 81) |
| Sex (% female) | 54/99 (55%) | 152/303 (50%) |
| Race/ethnicity (%) |  |  |
| White | 4/99 (4%) | 107/303 (35%) |
| Black | 1/99 (1%) | 12/303 (4%) |
| Hispanic | 93/99 (94%) | 168/303 (55%) |
| Asian | 0/99 (0%) | 5/303 (2%) |
| Other/Unknown | 1/99 (1%) | 11/303 (4%) |
| ***MICA\*008* allele copy number** |  |  |
| 0 copies | 65/99 (67%) | 168/303 (55%) |
| 1 copy | 32/99 (32%) | 110/303 (36%) |
| 2 copies | 3/99 (3%) | 25/303 (8%) |
| **COVID-19 status** |  |  |
| Nucleocapsid antibody seropositive (%) | 99/99 (100%) | 0/303 (0%) |
| Symptomatic COVID-19 (%) | 71/99 (72%) | 0/303 (0%) |

